# A phylogeny-aware sequence model captures site-specific conservation and dependencies in bacterial codon choice

**DOI:** 10.64898/2026.12.06.771670

**Authors:** Philipp Froehlich, Anja J. Engel, Daniel Kelvin, Heinz Koeppl

## Abstract

Beyond strain-specific codon usage bias, evolutionary constraints on translation, transcript structure and cotranslational folding give rise to site-specific conservation and dependencies between codons across a gene. To model these constraints, we train PhyloCodon, a 2.2-billion-parameter model, on unaligned coding sequences from 82,349 bacterial strains to predict codons from proteins and phylogenies. Without explicit conservation supervision, model confidence tracks site-specific conservation of synonymous codon choice in held-out genes. Codon accuracy rises with conservation (58.4–84.5%), reaching maximal error reduction relative to the most-frequent-codon baseline at the most conserved sites. PhyloCodon captures codon ramps and local and long-range dependencies consistent with predicted transcript secondary structure. It generalises to held-out clades up to 0.63 substitutions per site from nearest training relatives and, within training strains, to unseen genes below 10% codon identity to training matches. Here, we show that PhyloCodon learns signatures of evolutionary constraints, using a phylogenetic inductive bias towards homologues’ preferred codons.

## 1 Introduction

Understanding how evolutionary constraints shape DNA sequence variation is a central challenge in genomics [1]. Comparisons across species reveal patterns of conservation that provide evidence of functional importance [2]. In protein-coding genes, synonymous codon choice can influence protein production and cotranslational folding without changing the encoded amino acid sequence [3, 4]. Even when homologous proteins retain the same amino acid at a position, the synonymous codon used at that position may be strongly conserved or vary across strains [5–7].

Classical phylogenetic methods identify conserved sites using aligned homologous sequences and models of sequence evolution that incorporate tree topology and branch lengths to account for shared ancestry [1]. For predicting or generating coding sequences, however, codon preferences at individual sites need to be considered in their sequence context. Experimental studies show that synonymous codon choices can interact, affecting translation [8, 9] and cellular fitness [10]. Synonymous recoding can also perturb cotranslational folding even when overall codon frequencies remain similar [4]. These context-dependent preferences and interactions can be viewed as a statistical grammar of synonymous codon choice, shaped by evolutionary constraints [11]. Genomic sequence models offer a complementary approach to classical phylogenetic methods by learning dependencies between positions and recurring patterns across sequence contexts, including patterns shared by nonhomologous sequences [12].

At the gene level, Sidi et al. [13] recently found that neural networks predicted native codons more accurately in genes with conserved orthologues than in genes without them. Motivated by this finding and the broader goal of understanding functional constraints on synonymous codon choice, we hypothesised that a sequence model conditioned on protein sequences and strain phylogeny could learn site-specific signatures of evolutionary constraints and use them to generalise across genes and strains. During training, the model encounters homologous sequences from different strains. We reasoned that shared amino acid contexts, together with phylogenetic relationships encoded by a graph neural network, could help the model learn site-specific codon preferences that recur across homologous sequences. Consistent codon use in similar sequence and phylogenetic contexts would reinforce particular synonymous choices, whereas variable use would support alternative encodings. We therefore expected the relationship between conservation and predictability to extend to individual sites within genes, with native codons being more predictable where synonymous codon choice is more strongly conserved. The model’s predicted distributions over synonymous codons should also be more concentrated at these sites than at variable ones.

To this end, we introduce PhyloCodon, a 2.2-billion-parameter Transformer-based sequence model that predicts coding sequences from protein sequences and phylogenetic context (Fig. 1). We trained PhyloCodon on coding sequences from 82,349 bacterial strains represented in the Genome Taxonomy Database (GTDB) r226 bacterial reference phylogeny (bac120) [14]. A graph neural network encodes the tree topology and branch lengths connecting a target strain to its neighbouring relatives to condition prediction on phylogenetic context (Fig. 2). Strain-level phylogenetic context can be reused across genes, including those without a usable homologue alignment, and supports prediction for unseen strains placed into the phylogeny.

**Fig. 1:**
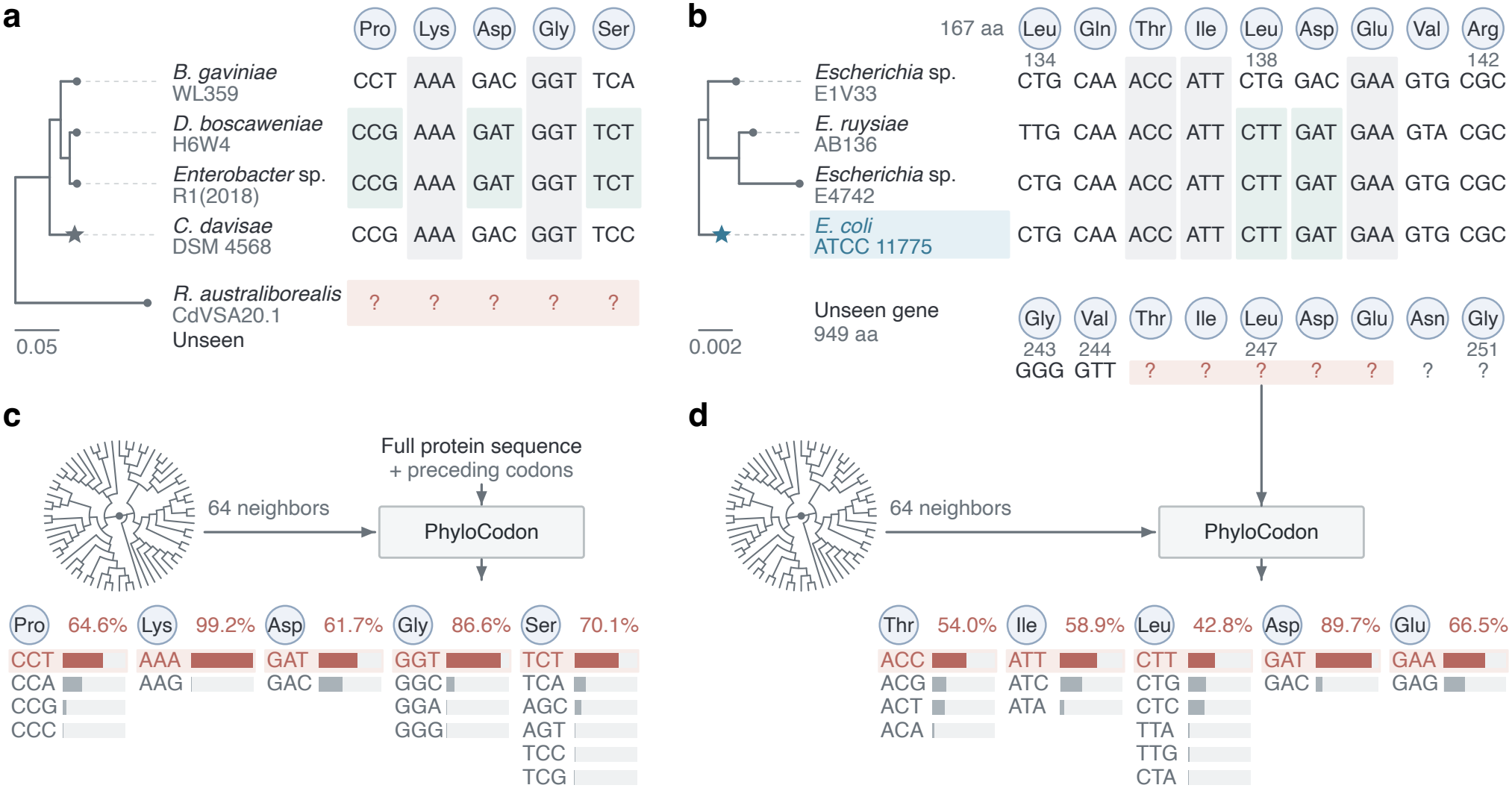
Phylogenetically conditioned codon prediction for unseen strains and genes. Examples illustrate prediction for an unseen strain (**a**, **c**) and an unseen gene (**b**, **d**). (**a**) Synonymous codon variation in the PKDGS motif, conserved at the amino acid level across the four closest training references to the unseen strain *Rosenbergiella australiborealis* CdVSA20.1 within its 64-neighbour phylogenetic context. The grey star marks the closest reference, *Cedecea davisae* DSM 4568 (patristic distance 0.22098 substitutions per site). (**b**) Shared TILDE motif in 167-residue proteins encoded by training genes and an unseen 949-residue protein from *Escherichia coli* ATCC 11775. The blue star marks the gene from the same strain as the unseen gene. (**a**, **b**) Grey and teal shading indicate codons shared across all displayed reference sequences or the indicated subsets, respectively. Branch lengths are expressed in substitutions per site. (**c**, **d**) Predicted synonymous codon probabilities for the five target residues in (**a**) and (**b**), respectively. Each distribution is conditioned on the full amino acid sequence, native preceding codons and a 64-neighbour phylogenetic context. The highlighted first row shows the native codons observed in the unseen strain (**c**) or the unseen gene (**d**). Percentages indicate the probabilities assigned to these codons by PhyloCodon. Native codons rank first at all illustrated sites. The circular tree schematic represents two distinct 64-neighbour phylogenetic contexts.

**Fig. 2:**
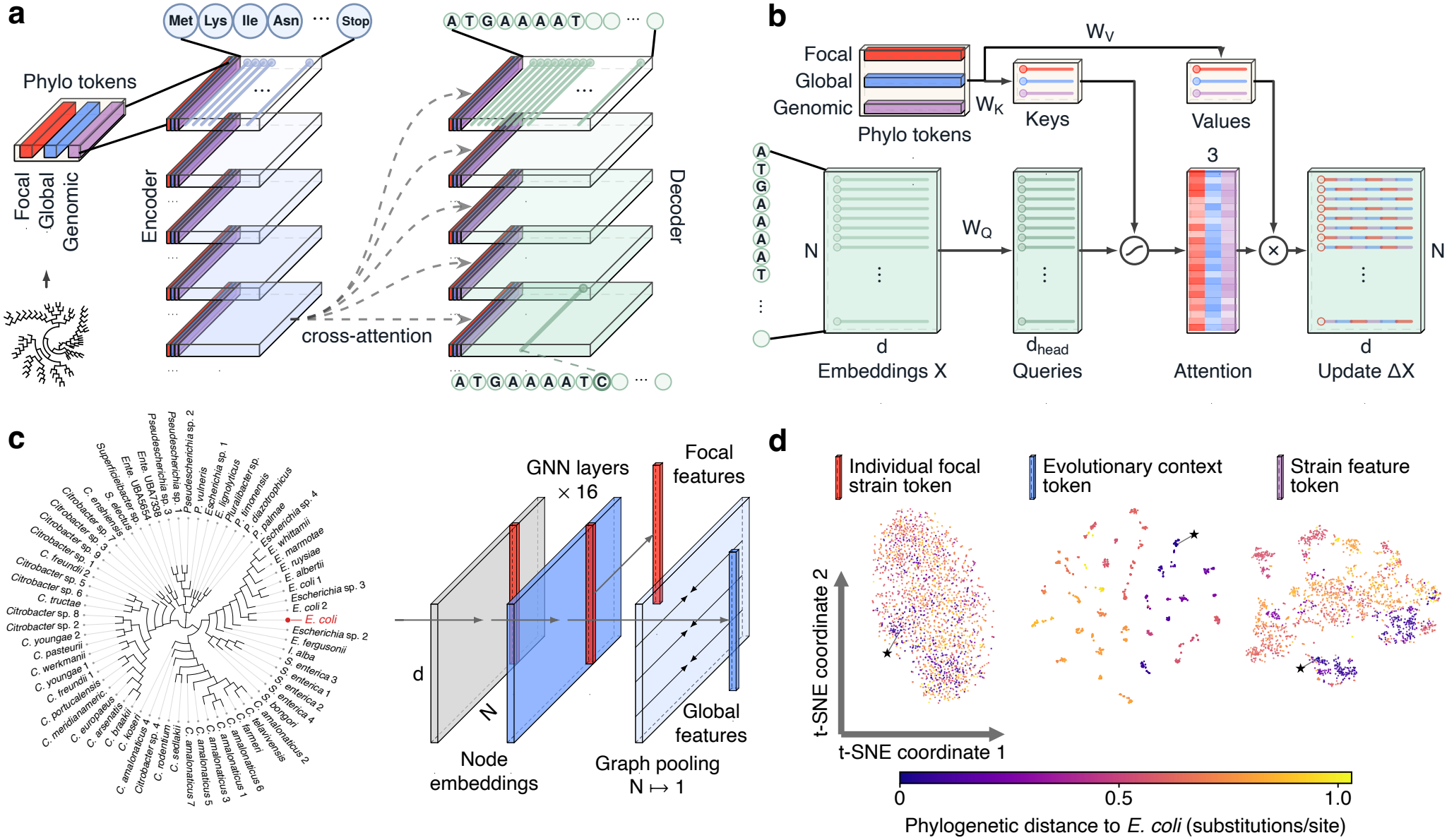
Phylogenetically conditioned coding-sequence prediction by PhyloCodon. (**a**) The encoder processes the input amino acid sequence. Shaded encoder and decoder blocks depict sequence representations at successive layers; each line represents the hidden-state vector at one amino acid or nucleotide position, respectively. The decoder attends to the encoder output and generates the coding sequence autoregressively, one nucleotide at a time given the preceding nucleotides. Both encoder and decoder attend to three phylogenetically informed strain tokens (Phylo tokens). (**b**) Phylogenetic cross-attention in a decoder layer. Decoder representations are projected into queries and the Phylo tokens into keys and values. A sigmoid applied independently to each scaled query–key score gives the attention weights. The weighted values produce an update Δ*X*, which is added to the sequence representation. (**c**) Construction of Phylo tokens for a focal *Escherichia coli* strain (red tip) and its 64 nearest neighbours in the Genome Taxonomy Database (GTDB) r226 phylogeny. The shaded matrices show node embeddings, with each column representing a graph node and the red column corresponding to the focal strain. A multilayer perceptron encodes 19 genomic features of the focal strain, including genome size, GC content and coding density, and the resulting representation is projected into the strain feature token (*Genomic*, purple). After 16 graph neural network layers, the updated focal-node representation is projected into the individual focal strain token (*Focal*, red). The evolutionary context token (*Global*, blue) is computed by combining the final representations of all graph nodes using learned attention weights. (**d**) Separate t-distributed stochastic neighbour embedding (t-SNE) projections of the three Phylo token types for 2,000 training strains selected by phylogenetic proximity to the focal *E. coli* strain in **c**, marked by a black star in each projection. Each point represents a strain serving as the focal node of its own 64-neighbour graph. Colours indicate the median phylogenetic distance to the reference strain among the displayed members of each genus.

Related approaches incorporate evolutionary information into sequence models through phylogenetic training objectives and aligned homologues. For variant effect prediction, several use multiple sequence alignments (MSAs): PhyloGPN [15] uses multispecies alignments and a phylogenetic likelihood during training, but requires only a single sequence at inference. GPN-Star [16] uses aligned sequences as inputs during both training and inference, integrating them through cross-attention informed by evolutionary distances. OrthologTransformer [17] learns from orthologous gene pairs to adapt coding sequences to new hosts while allowing amino acid changes. For coding-sequence prediction, PINATA [18] uses MSA-derived position-specific codon distributions during training and inference. PhyloCodon instead learns from unaligned coding sequences without target-gene alignments during training or inference. It can thus be viewed as amortising the inference of lineage-dependent codon preferences across genes and strains. Once trained, it combines learned sequence patterns with phylogenetic context to predict codon preferences for new sequences. This could support sequence design for new protein–host combinations [19], including heterologous proteins lacking close homologues in the expression host [20, 21].

For alignment-free coding-sequence prediction, CodonTransformer [22] uses organism identifiers supplied together with protein sequences, whereas CodonTranslator [23] combines embeddings of hierarchical taxonomic lineages with pretrained protein representations. PhyloCodon instead represents the target strain jointly with its training relatives through the topology and branch lengths of their connecting subtree, explicitly encoding both their branching relationships and evolutionary distances. Sakharova and Lareau [24] used protein language model representations to predict position-specific preferences for faster- and slower-translated codons in yeast, linking these preferences to protein structural and functional context.

Here, we show that PhyloCodon’s predicted distributions over synonymous codons reflect site-specific conservation of codon choice in held-out genes, i.e., genes excluded from training, without target-gene alignments as model inputs or conservation scores as training labels. We assess how these learned preferences transfer to strains from entirely held-out clades (*inter-strain prediction*; Fig. 1a,c) and to unseen genes within training strains (*intra-strain prediction*; Fig. 1b,d). Even for phylogenetically distant strains (0.55–0.63 expected amino acid substitutions per site from the nearest training strain; *inter-strain prediction*) and genes with less than 10% codon identity to their closest detected training match (*intra-strain prediction*), PhyloCodon achieves higher native-codon accuracy than most-frequent-codon (MFC) baselines, with a target-strain oracle baseline used for inter-strain prediction (Fig. 3). These gains indicate that PhyloCodon captures context-dependent regularities in synonymous codon choice beyond strain-specific codon usage bias. PhyloCodon also captures long-range dependencies between synonymous codon choices consistent with predicted mRNA base pairing, without explicit structural supervision. Generated sequences reproduce codon ramps in held-out genes with strong native ramps, although with reduced magnitude (Fig. 4). The association between entropy-based predictive confidence and conservation persists after controlling for gene identity and sequence features. An *Enterobacteriaceae*-only ablation suggests that phylogenetic conditioning provides an inductive bias towards the codon consensus among homologues encoding the same amino acid (Fig. 5). Our findings motivate evaluating PhyloCodon’s predicted codon distributions as a guide for multi-objective sequence design that preserves strongly preferred codon choices while selecting among similarly supported synonymous alternatives to optimise codon adaptation or predicted mRNA structural stability.

**Fig. 3:**
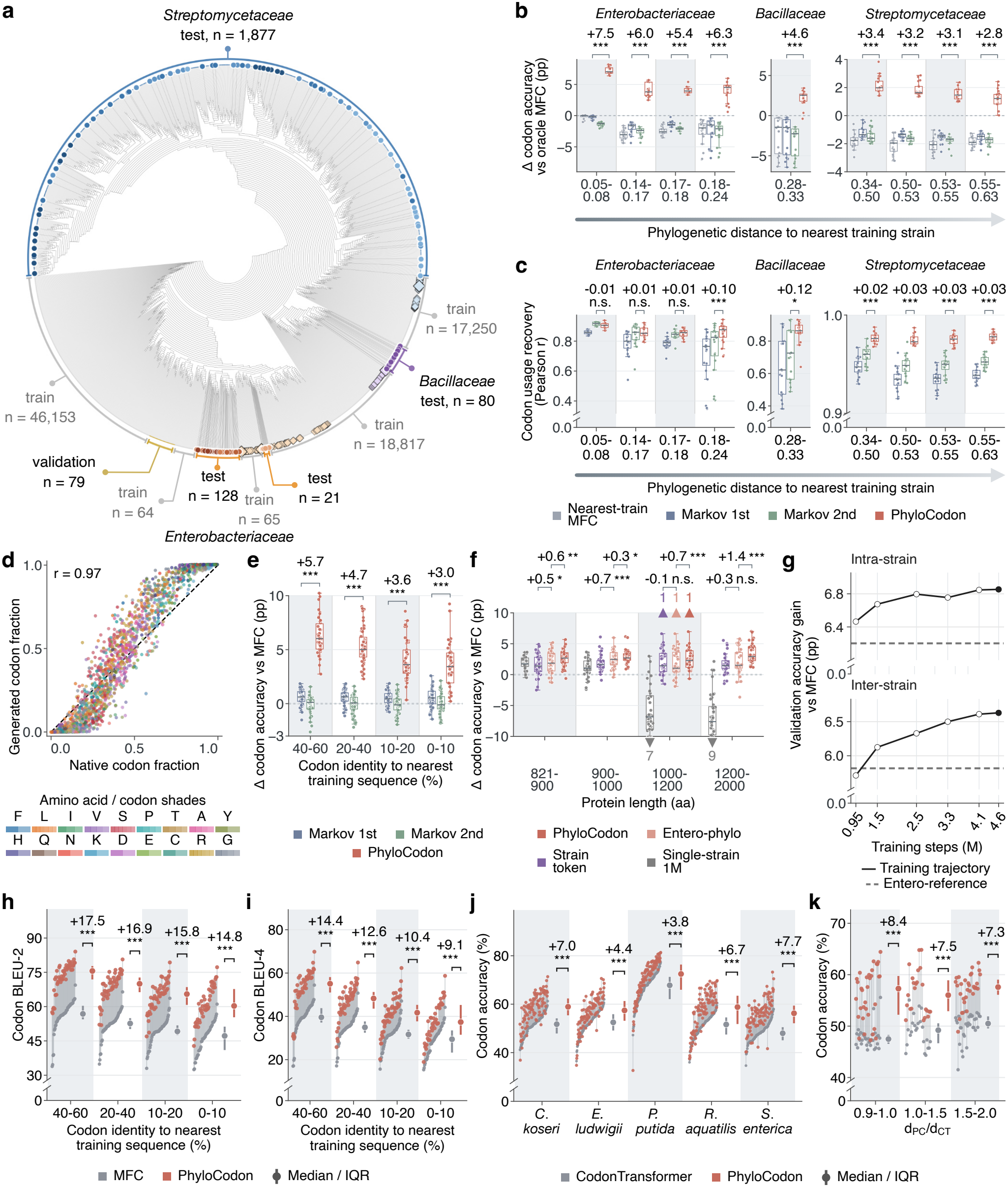
Generalisation and recovery of natural codon usage by PhyloCodon. (**a**) Bacterial phylogeny showing training and evaluation cohorts. (**b**) Inter-strain mean codon-accuracy gains over target-strain most-frequent-codon (MFC) oracle predictions for *Enterobacteriaceae* (80 strains), *Bacillaceae* (20) and *Streptomycetaceae* (80), grouped by phylogenetic distance to the nearest training strain. (**c**) Corresponding Pearson correlations between native and generated codon frequencies conditional on amino acid identity. (**d**) Intra-strain native versus generated conditional codon frequencies: 9,806 held-out genes, 50 training strains, 2,950 strain–codon combinations (Pearson’s *r* = 0.974). Colours distinguish amino acids; shades distinguish synonymous codons. (**e**) Accuracy gains over MFC by codon identity to the closest detected training match, using the cohort in **d**. (**f**) Greedy autoregressive accuracy gains over MFC across protein-length bins for 40 *Enterobacteriaceae* training strains: PhyloCodon, *Enterobacteriaceae*-only phylogenetic and strain-token models, and single-strain 1-million-parameter Transformers. (**d–f**) First 800 codons scored. (**g**) PhyloCodon’s teacher-forced intra- and inter-strain validation accuracy gains over MFC during training; dashed lines show the *Enterobacteriaceae*-only phylogenetic reference. (**h,i**) Codon-level BLEU-2 and BLEU-4 (bilingual evaluation understudy) for greedy autoregressive PhyloCodon and MFC generation across identity bins (9,806 genes, 50 strains; first 800 codons). (**j**) Comparison with CodonTransformer: 500 genes from five shared training strains, excluded from PhyloCodon training (381 present in CodonTransformer training); first 800 codons. (**k**) Inter-strain comparison across 88 held-out strains, grouped by *r* = *d*_PC_*/d*_CT_, where *d*_PC_ and *d*_CT_ are distances to the nearest training strains of PhyloCodon and CodonTransformer, respectively (*n* = 33, 23 and 32). Accuracy gains are in percentage points (pp). Strain–bin groups require at least three genes (**e**, **h**, **i**). Boxplots show medians and interquartile ranges (IQRs); whiskers extend to outermost observations within 1.5 IQRs of the box. Triangles and counts indicate off-scale observations (**f**). In boxplots and paired plots, dots represent strains, except genes in **j**; lines connect paired scores and larger dots and bars show medians and IQRs (**h**–**k**). Brackets show mean paired differences. Two-sided paired Wilcoxon signed-rank tests use strains, except genes within strains in **j**. *P* values are nominal except Holm correction across five comparisons in **j**. *, ** and *** denote *P ≤* 0.05, *P ≤* 0.01 and *P ≤* 0.001; n.s., not significant.

**Fig. 4:**
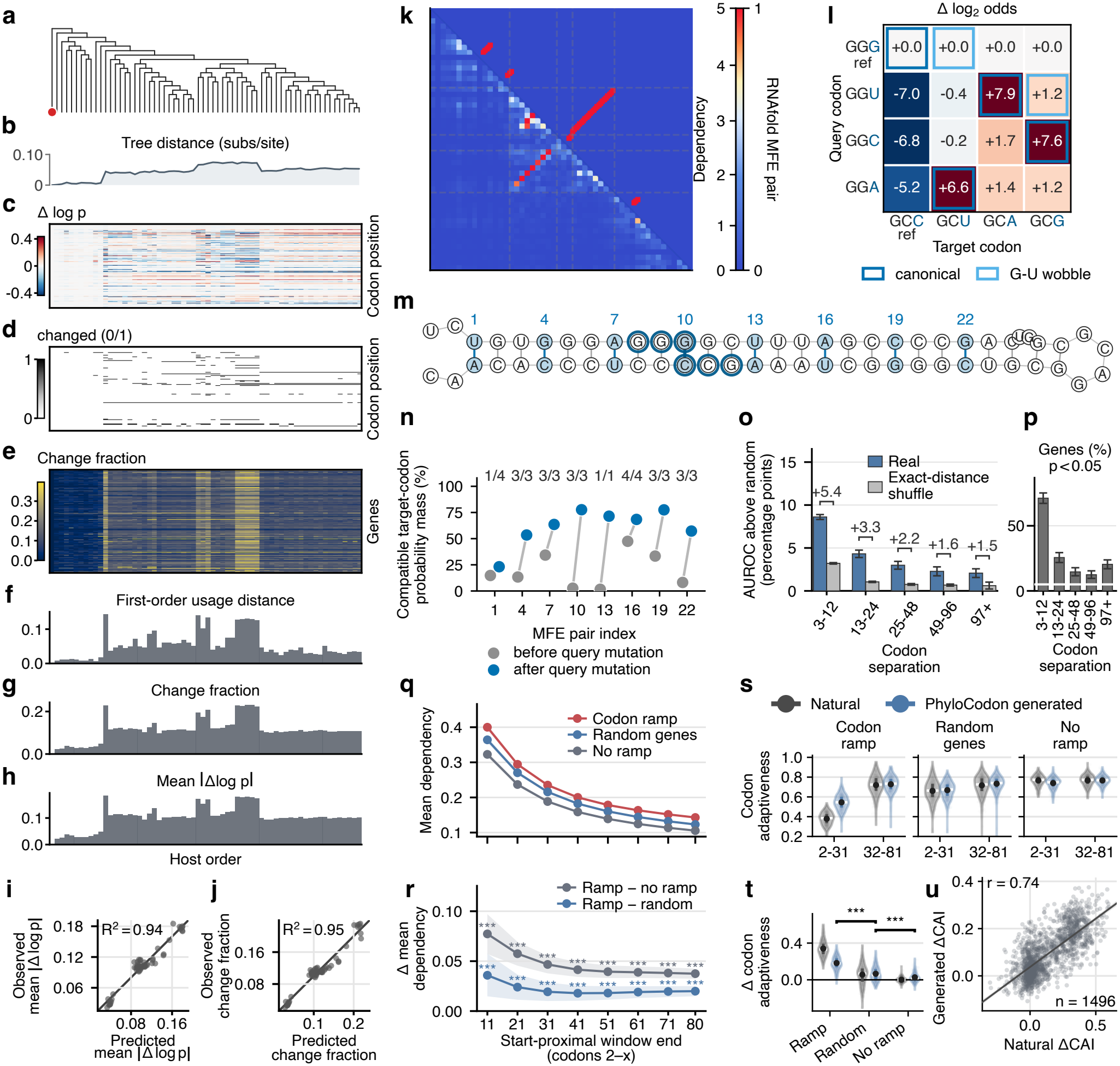
Interpretability analyses of PhyloCodon. **(a–j)** Host conditioning of reference *Escherichia coli* genes across 64 strains, with fixed amino-acid inputs and greedy autoregressive generation. **(a)** Strain phylogeny; the red point marks the reference. Host order is shared in **(a–h)**. **(b)** Phylogenetic distance from the reference. **(c)** Changes in generated-codon log probabilities and **(d)** identities for *ompA*, relative to reference-conditioned generation. **(e)** Codon-change fractions across genes and hosts. **(f)** Hellinger distance between each strain’s natural codon-usage distribution and the reference distribution. **(g)** Codon-change fraction and **(h)** mean absolute log-probability change for each host, averaged over all valid codon positions across genes. **(i)** Observed versus fitted mean absolute log-probability change and **(j)** codon-change fraction from regression on codon-usage and phylogenetic distances (63 alternative hosts). **(k)** Codon dependencies (lower triangle) and RNAfold minimum-free-energy (MFE) base pairs (upper triangle) in a *Lysobacter* valyl-tRNA synthetase region. **(l)** Target-codon log_2_-odds changes following synonymous query substitutions. **(m)** RNAfold structure with tested pairs in blue and the GGG/GCC example from **(l)** outlined. **(n)** Mean total probability of codons compatible with the new base, before and after substitution. Fractions show how often the top prediction was compatible. **(o)** Mean area under the receiver operating characteristic curve (AUROC) above chance for predicting RNAfold base pairs, compared with exact-codon-distance shuffles. **(p)** Percentage of genes with AUROC above the shuffle mean and nominal one-sided empirical *P <* 0.05; the horizontal line marks 5%. **(q)** Mean dependency within codons 2–*x* for ramp, random-background and no-ramp groups. **(r)** Ramp-minus-control differences. **(s)** Regional codon adaptation index (CAI) at codons 2–31 and 32–81 for natural and generated sequences (*n* = 499, 498, 499 for ramp, random-background and no-ramp groups). **(t)** Ramp strength, ΔCAI = CAI_32–81_ − CAI_2–31_. **(u)** Natural versus generated ramp strength (*n* = 1,496); least-squares fit. Sample sizes: 500 genes in **(e,g–j)**, per bin in **(o,p)** and per group in **(q,r)**. Generated values in **(s–u)** average 16 sampling runs per gene. Dots and bars show medians and interquartile ranges in **(s,t)**. Error bars and shading show 95% bootstrap confidence intervals in **(o,p,r,u)** and ± standard error of the mean in **(q)**. In **(r,t)**, *** denotes Benjamini–Hochberg-adjusted *P <* 0.001 from two-sided Mann–Whitney *U* tests.

**Fig. 5:**
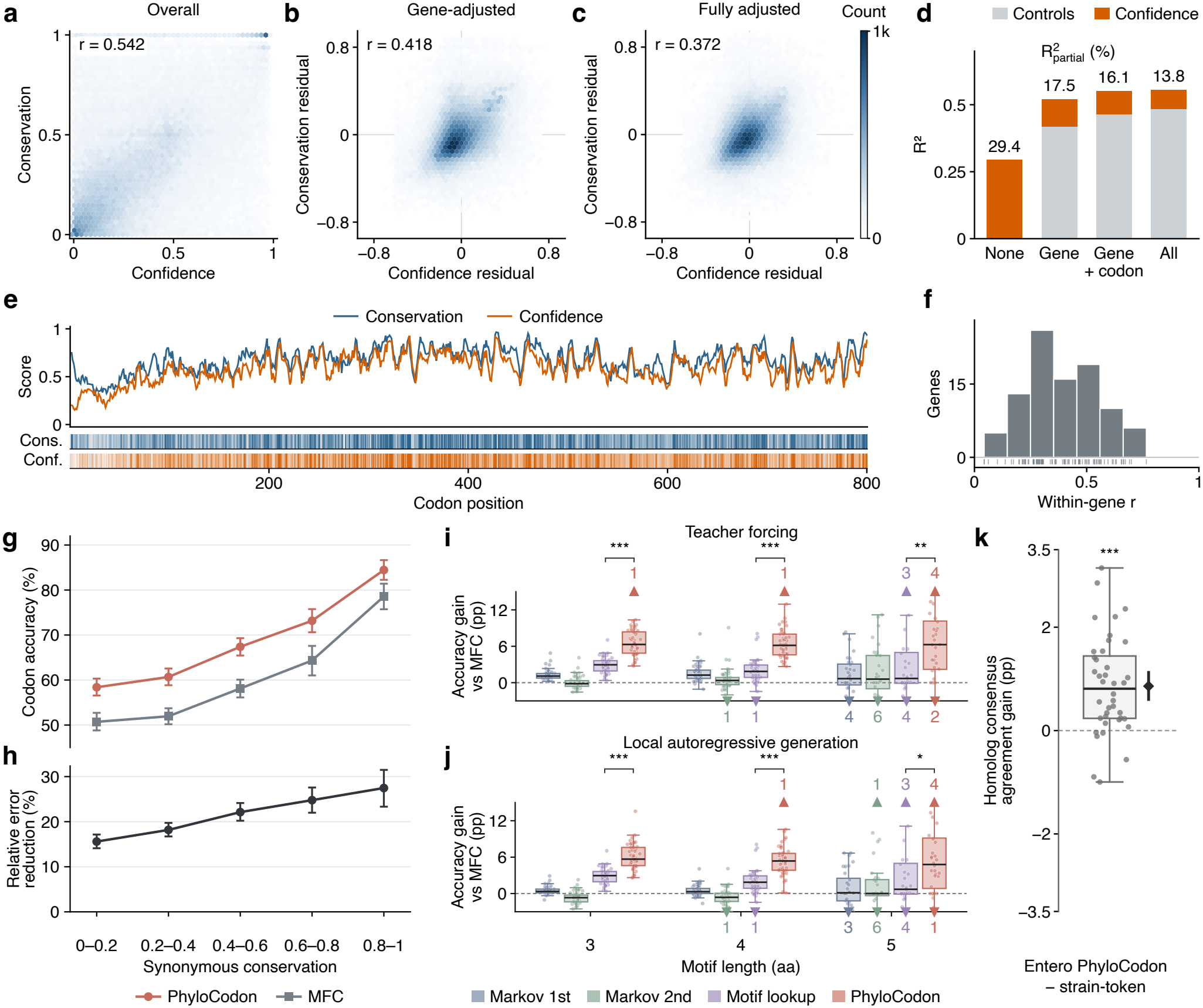
Synonymous conservation, model predictions and agreement with homologue consensus. **(a–c)** Synonymous conservation versus model confidence across 68,077 codon positions in 95 genes. Both measures are defined as 1 - *H/* ln *K*, where *K* is the number of synonymous codons, and *H* is the entropy of codon frequencies among homologues (conservation) or model probabilities (confidence), conditional on amino acid identity. **(a)** Observed conservation and confidence. **(b, c)** Residuals of both variables after adjustment for gene identity alone **(b)** or for gene identity and sequence features **(c)**. Each panel depicts Pearson’s *r*. **(d)** Variance in conservation explained by confidence (orange) after adjustment for controls (grey). Labels give partial *R*^2^ (%). **(e)** Conservation and confidence along an example gene. Upper: lines show moving averages over five successive observations. Lower: strips show values at individual codon positions. **(f)** Histogram of within-gene Pearson correlations between conservation and confidence. Each tick below the histogram represents one gene. **(g)** Teacher-forced PhyloCodon accuracy and organism-specific most-frequent-codon (MFC) accuracy across five conservation bins (999,047 positions, 1,419 genes, 54 organisms). **(h)** Relative error reduction of PhyloCodon predictions compared with MFC (%). **(g, h)** Error bars show 95% bootstrap confidence intervals for each bin, obtained by resampling organisms. **(i,j)** Codon accuracy gains over MFC (percentage points) for three-, four- and five-amino-acid motifs under **(i)** teacher forcing and **(j)** local autoregressive generation. Dots denote organism means (*n* = 50, 50 and 32, respectively); triangles mark off-scale observations with numbers showing their counts. Full-range plots are shown in Supplementary Fig. 2. Brackets compare PhyloCodon with motif lookup (two-sided paired Wilcoxon signed-rank tests; Benjamini–Hochberg correction across six comparisons; \**q <* 0.05, \*\**q <* 0.01, \*\*\**q <* 0.001). **(k)** Per-organism difference in teacher-forced agreement with the most frequent synonymous codon among homologues (*Enterobacteriaceae*-only PhyloCodon minus the corresponding strain-token model; 105,522 sites). Dots show differences in percentage points. The diamond and interval show the mean across organisms and its 95% bootstrap confidence interval. Agreement was higher for PhyloCodon in 34 of 40 organisms (one-sided exact binomial test, \*\*\**P <* 0.001). **(i–k)** Boxes show interquartile ranges, lines denote medians and whiskers extend to the most extreme observations within 1.5 interquartile ranges of the box.

## 2 Results

### Phylogeny-aware architecture

PhyloCodon predicts a coding sequence at the nucleotide level from an input amino acid sequence, conditioned on learned representations of the target (focal) strain’s phylogenetic context and genomic features. A graph neural network encodes this context by passing information along the subtree connecting the focal strain to its 64 nearest neighbours in the GTDB r226 bacterial phylogeny [14]. Tree topology represents the evolutionary relationships among strains, while branch lengths quantify evolutionary distances.

We trained PhyloCodon on coding sequences from 82,349 bacterial strains (Fig. 3a). The sequence model receives phylogenetic and genomic information through three learned strain tokens, called Phylo tokens (Fig. 2a–c). A multilayer perceptron encodes 19 genomic features of the focal strain, including genome size, GC content and coding density, and the resulting representation is projected into the strain feature token. After 16 graph neural network layers, the resulting focal node representation is projected into the individual focal strain token (red in Fig. 2c). The evolutionary context token is computed by combining the final representations of all graph nodes using learned attention weights (blue in Fig. 2c). The three Phylo tokens condition the amino acid encoder and nucleotide decoder through phylogenetic cross-attention, in which sequence representations attend to the Phylo tokens. Sigmoid activation independently weights each interaction between a sequence position and a Phylo token. The decoder generates the coding sequence autoregressively through next-nucleotide prediction.

We computed separate t-distributed stochastic neighbour embedding (t-SNE) projections of the three token types for 2,000 training strains selected by phylogenetic proximity to an *E. coli* reference strain (Fig. 2d). The evolutionary context tokens formed compact clusters of strains with similar genus-level phylogenetic distances to *E. coli*. The individual focal strain tokens showed greater mixing across this distance range. In the original 1,536-dimensional space, pairwise cosine distances between strains were almost uncorrelated between the individual focal strain and evolutionary context tokens (Spearman’s *ρ* = 0.014), suggesting that the two representations capture different information about the strain and its phylogenetic context.

### PhyloCodon generalises to held-out clades

Generalisation typically becomes more challenging as test data diverge from the training data [25, 26]. A held-out gene can still have a close training homologue, and shared codon patterns may aid prediction [27, 28]. Generalisation beyond close homologues is relevant to heterologous expression, where codons must be chosen for the intended host even when the protein comes from a distantly related organism [19]. Previous work studied how codon prediction accuracy varies with amino-acid similarity to training proteins [13]. Here, we assessed how codon prediction accuracy varied with phylogenetic distance to the nearest training strain (inter-strain generalisation) and with codon identity to the closest detected training sequence hit (intra-strain generalisation).

To test inter-strain generalisation across phylogenetic distances, we held out entire clades from training and evaluated PhyloCodon on 180 strains from those clades (Fig. 3a). Distance to the nearest training strain was lowest for the 80 *Enterobacteriaceae* strains (0.05–0.24 substitutions per site), intermediate for the 20 *Bacillaceae* strains (0.28–0.33), and highest for the 80 *Streptomycetaceae* strains (0.34–0.63). The most-frequent-codon (MFC) oracle baseline chose the most frequent codon for each amino acid in the target strain’s evaluation genes. The MFC baseline is the strongest position-independent baseline for pooled codon accuracy when all positions are weighted equally. The first- and second-order Markov baselines used codon-pair and codon-triplet frequencies, respectively, from the nearest training strain.

PhyloCodon was the only method with a positive median codon-accuracy gain over the MFC oracle in all nine phylogenetic distance groups (Fig. 3b). It also outperformed the first-order Markov model in every group. PhyloCodon’s mean paired accuracy gain over the first-order Markov model generally narrowed with distance, from 7.5 percentage points in the closest group to 2.8 points in the most distant group (0.55–0.63 substitutions per site; all nine nominal *P ≤* 0.001). At the strain level, PhyloCodon recovered synonymous codon frequencies more accurately than the second-order Markov model in the six groups farthest from the training set (Fig. 3c). In the three closest groups, we found no significant difference between PhyloCodon and the Markov model. In the most distant *Enterobacteriaceae* group, the mean paired gain in Pearson’s *r* was +0.10. Gains were +0.12 in *Bacillaceae* and +0.02 to +0.03 across all four *Streptomycetaceae* groups (all six nominal *P ≤* 0.05).

PhyloCodon’s advantage thus extended beyond predicting individual native codons to recovering strain-level codon-usage biases. In the six more distant groups, it recovered synonymous codon frequencies more accurately than the second-order Markov model, even though this baseline was fitted directly to codon-triplet frequencies from the nearest training strain.

### Native codon prediction beyond close training matches

To test intra-strain generalisation, we evaluated greedy autoregressive generation on 9,806 held-out genes from 50 training strains. We scored the first 800 codons of each gene. Generated codon frequencies conditional on amino acid identity closely tracked the corresponding native frequencies across 2,950 strain–codon combinations (50 strains and 59 codons; Pearson’s *r* = 0.974; Fig. 3d). We next compared predicted and native codons at individual positions. To examine how accuracy varied with similarity to the training data, we grouped genes by codon identity to the closest detected training hit (Fig. 3e). The lowest identity bin (*<* 10%) also included genes with no detectable training hit. PhyloCodon’s mean paired accuracy gain over the first-order Markov model was 5.7 percentage points at 40–60% identity and 3.0 points below 10% identity (all four nominal *P ≤* 0.001).

We asked whether PhyloCodon could recover the local “phrasing” of coding DNA. Adapting BLEU (bilingual evaluation understudy) [29] from machine translation, we treated codons as words and compared generated and native sequences by matching strings of up to two (BLEU-2) or four (BLEU-4) consecutive codons. Across 9,806 held-out genes from the same 50 strains, PhyloCodon outperformed MFC on both measures in every identity bin (all eight nominal *P ≤* 0.001). Even in the lowest identity bin (*<* 10%), the mean paired gains over MFC were 14.8 BLEU-2 points and 9.1 BLEU-4 points (Fig. 3h,i).

These results suggest that PhyloCodon learns regularities in synonymous codon choice that generalise beyond close matches in the training data.

### Model comparisons and performance during training

Across 40 *Enterobacteriaceae* training strains, we compared full PhyloCodon (2.2 B parameters), an *Enterobacteriaceae*-only phylogenetic model (62.24 M), an *Enterobacteriaceae*-only strain-token model (59.12 M) and independent single-strain Transformers (1.04 M each) on held-out genes encoding proteins of 821–2,000 amino acids. All models were trained on proteins of at most 800 amino acids. Protein length therefore provided a common axis for assessing generalisation beyond the training length range. We evaluated greedy autoregressive generation over the first 800 codons of each gene (Fig. 3f).

The two *Enterobacteriaceae*-only models used matched Transformer backbones, with the additional parameters in the phylogenetic model arising from phylogenetic conditioning. The phylogenetic model exceeded the strain-token model in native-codon accuracy by 0.5 and 0.7 percentage points in the 821–899 and 900–999 amino acid bins, respectively. Differences in the two longer bins were not statistically significant. These results suggest that phylogenetic conditioning provides a useful inductive bias even within a single family.

Full PhyloCodon significantly outperformed the *Enterobacteriaceae*-only phylogenetic model in all four length bins, with the largest mean paired accuracy gain in the longest bin (1.4 percentage points at 1,200–2,000 amino acids). This advantage suggests that the full model learns regularities in synonymous codon choice that generalise more effectively to genes outside the training distribution.

We next analysed full PhyloCodon’s validation accuracy curves during training, using the trained *Enterobacteriaceae*-only phylogenetic model as a reference. We measured teacher-forced codon accuracy on intra-strain and inter-strain validation sets (Fig. 3g). Full PhyloCodon surpassed this reference early in training: by the first evaluated checkpoint (0.95 million steps) for intra-strain validation and by 1.5 million steps for inter-strain validation. Intra-strain accuracy changed little after 2.5 million steps, whereas inter-strain accuracy increased at every evaluated checkpoint through 4.6 million steps. This pattern suggests that continued training improves the transfer of learned codon preferences to unseen strains.

For intra-strain generalisation, we compared PhyloCodon directly with CodonTransformer, an established multispecies codon prediction model [22], testing the same proteins. We evaluated 100 genes from each of five strains seen by both models during training. All 500 genes were excluded from PhyloCodon training, whereas 381 (76.2%) exactly matched coding sequences in CodonTransformer’s released training data. PhyloCodon recovered more native codons than CodonTransformer in 467 of 500 genes (93.4%) and achieved higher mean accuracy in all five strains (Fig. 3j), with mean paired gains of 3.8–7.7 percentage points (all five Holm-adjusted *P ≤* 0.001).

For inter-strain generalisation, we compared the models on 88 strains held out from PhyloCodon training and absent from CodonTransformer’s training sources. We grouped strains by the ratio of their phylogenetic distances to the nearest training source for each model. PhyloCodon outperformed CodonTransformer in all three distance-ratio groups, with mean paired accuracy gains of 8.4, 7.5 and 7.3 percentage points as the ratio *d*_PC_*/d*_CT_ increased (Fig. 3**k**) (all three nominal *P ≤* 0.001). In the last group, comprising 32 strains, the nearest PhyloCodon training strain was at least 1.5 times as distant as the nearest mapped CodonTransformer source. PhyloCodon’s accuracy advantage therefore persisted even when training-strain proximity favoured CodonTransformer.

### PhyloCodon captures biologically structured codon usage

To assess fine-scale host sensitivity after training across 82,349 strains, we generated one coding sequence per gene and host for 500 reference *Escherichia coli* genes using greedy autoregressive decoding. We conditioned generation on the reference strain and its 63 nearest phylogenetic neighbours, each serving as the focal strain in its corresponding phylogenetic context graph (Fig. 4a,b). With amino-acid inputs held fixed, changing the host altered codon identities and generated-codon log probabilities, as illustrated for *ompA* (Fig. 4c,d). Across alternative hosts, the median fraction of codon changes relative to reference-conditioned predictions was 10.9% (Fig. 4e,g), and the median host-level mean absolute log-probability change was 0.102 nats (natural logarithm units) per codon (Fig. 4h). Codon-usage and phylogenetic distances jointly explained much of the between-host variation in mean absolute log-probability change and the fraction of codon changes (fitted *R*^2^ = 0.94 and 0.95, respectively; Fig. 4i,j), indicating that host-dependent predictions closely tracked natural codon-usage divergence and phylogenetic distance.

We next characterised codon dependencies within genes by measuring how synonymous mutations altered predictions at other positions, analogous to the nucleotide dependency analysis of Tomaz da Silva et al. [12]. PhyloCodon captured codon interactions consistent with predicted RNA secondary structure despite receiving no explicit structural supervision. In a region of the *Lysobacter* valyl-tRNA synthetase coding sequence, synonymous substitutions at one site (the query) shifted codon preferences at the predicted pairing partner (the target) towards alternatives compatible with the substituted nucleotide (Fig. 4k,l). Across eight paired positions in the illustrated stem, the highest-probability target codon was pairing-compatible after 21 of 24 synonymous substitutions. All three exceptions occurred at terminal pair 1 (Fig. 4m,n). Refolding with RNAfold [30] predicted loss of this terminal pair after each of the four substitutions tested at this site, while preserving all 25 remaining reference base pairs in the analysed region. This provides a possible structural explanation for the less consistent preference for pairing-compatible codons at this position.

Across 500 held-out genes, we compared PhyloCodon’s codon dependencies with RNAfold-predicted mRNA structures. We tested whether codon pairs linked by predicted base pairing had stronger dependencies than other codon pairs, while controlling for their separation along the sequence. Mean AUROC (area under the receiver operating characteristic curve) exceeded that of exact distance shuffles in every separation bin (Fig. 4o). The advantage was 5.4 percentage points at separations of 3–12 codons and 1.5 points at ≥ 97 codons. AUROC exceeded the shuffle mean in 356 of 500 genes (71.2%) at 3–12 codons and in 102 of 500 genes (20.4%) at ≥ 97 codons (nominal one-sided empirical *P <* 0.05; Fig. 4p). These results show that PhyloCodon captures sequence dependencies consistent with predicted RNA base-pairing constraints, including between sites separated by ≥ 97 codons.

Finally, we asked whether PhyloCodon learned position- and context-dependent patterns in codon usage. To this end, we analysed codon ramps, characterised by lower codon adaptiveness near the start of a coding sequence than further downstream [31]. Ramp genes, identified independently of model scores, exhibited stronger dependencies than random-background and no-ramp controls across all examined windows (Fig. 4q,r). For ramp genes, generated sequences retained the start-proximal ramp, with lower codon adaptiveness at codons 2–31 than at codons 32–81, although the difference was smaller than in natural sequences (Fig. 4s,t). Natural and generated ramp strengths correlated across the combined groups (Pearson’s *r* = 0.74, *n* = 1,496; Fig. 4u), showing that the model reproduces regional codon-usage patterns alongside context-dependent codon interactions.

### PhyloCodon learns signatures of evolutionary constraints

Across 68,077 codon positions in 95 genes, PhyloCodon was more confident at conserved positions, where homologues showed a stronger preference for one synonymous codon (Pearson’s *r* = 0.542; Fig. 5a). The correlation persisted after adjustment for gene identity (*r* = 0.418; Fig. 5b) and after further adjustment for sequence features (*r* = 0.372; Fig. 5c). PhyloCodon’s confidence explained 29.4% of the total variance in conservation and 13.8% of the variance remaining after adjustment for gene identity and sequence features (Fig. 5d). In the shown example gene, confidence closely tracked the conservation profile along the coding sequence (*r* = 0.766 before smoothing; Fig. 5e). The strength of this within-gene association varied across genes (Fig. 5f).

Across 1,419 held-out genes from 54 organisms, PhyloCodon’s teacher-forced codon accuracy rose from 58.4% in the lowest conservation bin to 84.5% in the highest. Accuracy of the organism-specific most-frequent-codon (MFC) baseline rose from 50.7% to 78.6% (Fig. 5g). PhyloCodon exceeded MFC in every bin. The absolute gain peaked in the middle bin (9.3 percentage points), whereas relative error reduction was greatest in the highest bin (27.5%, compared with 15.6% in the lowest; Fig. 5h).

For three-, four- and five-residue motifs selected using training genes, motif lookup yielded positive median accuracy gains over MFC in held-out genes, indicating that motif-associated codon preferences generalised across genes. PhyloCodon further outperformed motif lookup at all three motif lengths under both teacher forcing and local autoregressive generation (all six Benjamini–Hochberg-adjusted *q <* 0.05; Fig. 5i,j). These results suggest that PhyloCodon captures transferable patterns in synonymous codon choice beyond those represented by motif-specific codon frequencies alone.

*Enterobacteriaceae*-only PhyloCodon (62.24 M parameters) had 0.86 percentage points higher mean agreement with the homologue consensus than the strain-token model (95% bootstrap CI, 0.57–1.15). Agreement was higher in 34 of 40 organisms (one-sided exact binomial *P <* 0.001; Fig. 5k), suggesting that phylogenetic conditioning provides an inductive bias towards synonymous codon choices favoured among homologues.

Together, these results support the interpretation that PhyloCodon learns signatures of evolutionary constraints on synonymous codon choice.

## 3 Discussion

In conclusion, PhyloCodon learns site-specific signatures of synonymous conservation from unaligned coding sequences. More conserved synonymous sites show both higher native-codon accuracy and greater entropy-based predictive confidence. Native-codon accuracy reaches 84.5% in the most conserved bin, which also shows the largest relative error reduction over the organism-specific most-frequent-codon baseline. The association between confidence and conservation persists after adjustment for gene identity and sequence features. In an *Enterobacteriaceae*-only ablation, phylogenetic conditioning shifts predictions towards the synonymous consensus of homologues relative to a strain-token model. The full model also generalises to held-out clades, including the entire *Streptomycetaceae* family (1,877 strains), and to genes with less than 10% codon identity to their closest detected training match. Together, these findings support the hypothesis that evolutionary constraints leave statistical signatures that a phylogeny-conditioned sequence model can learn through end-to-end codon backtranslation alone, without target-gene alignments as model inputs or conservation labels as training targets.

Beyond site-specific synonymous conservation, our results suggest that PhyloCodon also captures RNA structural constraints and positional preferences in coding sequences. Model-inferred dependencies between synonymous choices correspond to predicted local and long-range mRNA base pairing, consistent with evidence that genomic language models can learn RNA structural interactions through sequence prediction alone [12]. Genes with native codon ramps [31] show stronger dependencies near the start of their coding sequences than controls, and generated sequences reproduce these ramps in held-out genes, although with reduced magnitude. Together, these findings suggest that PhyloCodon learns aspects of a statistical grammar of synonymous codon choice, capturing position-specific preferences and dependencies beyond overall codon frequency statistics. Such context dependence is consistent with experimental evidence that mRNA structure and interactions between adjacent codons can influence expression [3, 8]. Synonymous choices can also influence cotranslational folding, as changes in local translation rates may alter the time available for nascent protein regions to fold before subsequent regions emerge from the ribosome [4]. Experiments have shown that codon optimisation can increase protein abundance while compromising protein structure and function [32].

Together, our findings and previous experimental results motivate heterologous sequence design informed by evolutionary constraints on synonymous codon choice. Optimisation driven primarily by host-wide codon frequencies or CAI may overlook local sequence constraints that shape synonymous codon preferences and modulate translation elongation rates [33]. Comparative analyses have linked conserved patterns of codon optimality and rarity to protein structural features [34, 35], while experiments show that recoding regions containing conserved slow codons can increase aggregation and impair protein function [36]. The correspondence between synonymous conservation, predictive accuracy and confidence therefore motivates testing PhyloCodon’s distributions as a sequence- and host-dependent prior for multi-objective design. Strongly supported codon choices could be preferentially retained, while additional objectives, such as codon adaptation, GC content or predicted mRNA structural stability, guide selection among similarly supported synonymous alternatives at lower-confidence sites.

Nevertheless, while the association between predictive confidence and synonymous conservation supports an evolutionary interpretation of the learned distributions, our analyses do not disentangle the contributions of mutation, genetic drift and selection to synonymous variation [37]. The observed relationship does not by itself establish the functional consequences of synonymous recoding. Likewise, low predictive confidence does not guarantee that synonymous substitutions are functionally tolerated, as it may reflect limited model knowledge in poorly represented sequence or phylogenetic contexts (epistemic uncertainty). Uncertainty arising from variability in synonymous codon choice given the model’s sequence and phylogenetic inputs (aleatoric uncertainty) may be consistent with functional flexibility, but can also reflect missing biological information, such as 5′ untranslated-region sequences.

Future work could jointly scale model capacity and training-data coverage, combining denser within-species sampling with broader prokaryotic diversity. Reported improvements with increasing model size in codon language models [11], alongside scaling studies in genomic and natural language models [38, 39], motivate systematic evaluation of how model capacity and training-data coverage affect generalisation. For PhyloCodon, increasing the number and phylogenetic diversity of training strains would expand the evolutionary contexts available for learning, beyond the sequence information provided by additional genes from existing strains. We hypothesise that exposure to more diverse phylogenetic neighbourhoods could help the graph neural network learn features shared across related lineages and improve its generalisation.

For eukaryotes, comparisons of joint and domain-specific training could test whether shared patterns of synonymous codon organisation support cross-domain transfer [35], using phylogenetic representations appropriate to each domain. Incorporating exon–intron context could help capture splicing-related constraints on synonymous choices. Extending the model to full-length mature transcripts would additionally incorporate untranslated regions, including conserved mammalian elements with RNA structures important for translational control [40]. These extensions could support transcript design that accounts for sequence constraints associated with splicing, RNA structure and translational regulation.

Experimental studies could test whether incorporating learned codon preferences into multi-objective design improves functional protein yield relative to designs optimised for codon adaptation and nucleotide composition alone. PhyloCodon could also prioritise synonymous variants for mechanistic studies of how codon choice influences protein expression and function.

## 4 Methods

Unless otherwise specified, we used the full 2.2-billion-parameter PhyloCodon checkpoint saved after 4.6 million training steps for all analyses.

### Training data and dataset splits

We selected bacterial species-representative genomes from GTDB r226 [14]. Annotated protein and coding sequences were downloaded for the corresponding assembly accessions using the NCBI Datasets command-line tool [41]. Within each assembly, coding sequences were paired with annotated proteins using protein identifiers, allowing matches with accession-version suffixes removed. Matched pairs with protein lengths of 30–2,000 amino acids were retained. Assemblies lacking either sequence file, coding sequences without a matching protein record and records without a genome-level split assignment were excluded.

For inter-strain evaluation, we combined phylogenetic holdouts within *Enterobacteriaceae* with complete family-level holdouts elsewhere in the bacterial phylogeny. Within *Enterobacteriaceae*, we partitioned 820 reference genomes by assigning non-overlapping subtrees to test and validation sets, targeting 20% and 10% of genomes, respectively. Candidate subtrees contained at least five genomes and were considered in decreasing order of size, with randomised ties. Subtrees were assigned greedily, first to testing and then to validation, without exceeding the respective target fractions. The resulting partition contained 576 training, 80 validation and 164 test genomes. The *Enterobacteriaceae* validation and test assignments were retained in the full bacterial partition to enable comparisons with models trained exclusively on that family. We additionally withheld all reference genomes assigned to *Bacillaceae* and *Streptomycetaceae* in GTDB r226. These family-level exclusions provided distinct held-out lineages while retaining other families from the same phyla in training. The resulting genome-level partition comprised 134,319 training, 80 validation and 2,247 test genomes, before accounting for sequence availability and processing filters.

For intra-strain evaluation, we withheld natural genes encoding proteins longer than 800 amino acids from sequence training and sampled evaluation cohorts from these genes within training strains. This length-based partition limited the computational cost of training on long sequences while providing a scalable gene-level holdout without requiring protein-family clustering across the full dataset. The held-out genes spanned a range of sequence similarities to training genes. When models shared the same training set, we assessed generalisation by grouping held-out genes according to their sequence similarity to training genes. For the ablation comparisons, where training sets differed, we used protein-length bins to compare how well the models generalised beyond the length range of natural training sequences.

After accounting for sequence availability and processing filters, the indexed dataset from genomes assigned to training contained 263,298,554 natural coding sequences from 82,349 bacterial strains. Of these sequences, 253,281,055 encoded proteins of at most 800 amino acids and were eligible for training. Eligible sequences were shuffled and distributed across GPUs without balancing sampling by strain.

### Model architecture

PhyloCodon comprises an eight-block phylogenetic graph neural network with 64-dimensional node representations, a projector that produces three phylogenetic tokens, and a transformer [42] with 32 encoder layers and 32 decoder layers. The transformer uses model dimension *d*_model_ = 1,536, 24 attention heads of dimension 64, GELU [43] feed-forward layers with inner dimension 6,144, and a configured dropout probability of 0.01. Architectural hyperparameters for all components are summarised in Supplementary Table 1. Amino acid sequences are tokenised over a 26-token vocabulary (20 canonical residues, selenocysteine `U`, stop `*`, and padding, start, end and unknown tokens) and coding DNA sequences over an 8-token vocabulary (`A`, `C`, `G`, `T` with `U` → `T`, plus padding, start, end and unknown `N`), both flanked by start and end tokens.

For each target (focal) strain, a two-layer multilayer perceptron maps its standardised genomic feature vector to a 64-dimensional representation that initialises the focal node. Context leaf nodes are initialised with learned 64-dimensional strain embeddings, while internal tree nodes are initialised to zero. Message passing on the connecting phylogenetic subgraph uses eight residual blocks (16 message-passing layers in total). Each block applies pre-normalised graph convolution (`GCNConv` [44], without degree normalisation), followed by single-head graph attention (`GATv2Conv`) [45]. The graph neural network was implemented using PyTorch Geometric [46]. Separate edge multilayer perceptrons, each with three input features and hidden width 16, produce the graph-convolution weights and graph-attention attributes. We construct three representations: the focal node’s genomic-feature representation before message passing, its representation after message passing, and a pooled representation obtained by single-query multi-head attention over all nodes after message passing. Linear projection and layer normalisation [47] map these representations to three 1,536-dimensional phylogenetic tokens (*Phylo tokens*): the *strain feature token*, *individual focal strain token* and *evolutionary context token*, respectively.

Both the bidirectional amino acid encoder and causal nucleotide decoder use float32 pre-layer normalisation and rotary positional embeddings [48] (base 10,000) in self-attention. The nucleotide decoder also attends to the amino acid encoder output through cross-attention [42, 49]. In layers 1–3 (zero-based indices 0–2) of both the encoder and decoder, sequence representations attend to the three Phylo tokens via residual cross-attention with query-only rotary embeddings and elementwise sigmoid weights 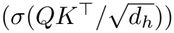 rather than softmax normalisation. An untied linear head maps final decoder states to nucleotide logits.

### Phylogenetic context and genomic features

For each focal strain, we selected its 64 nearest strains (excluding the focal strain) in the GTDB r226 bacterial reference phylogeny [14]. Neighbours were ranked by patristic distance, defined as the sum of branch lengths along the path between two strains. The context graph retained the focal strain, selected neighbours and all ancestral nodes along their paths to the tree root. While all non-focal leaf nodes were embedded via a learned strain lookup table, the focal node’s embedding was initialised to its genomic representation so that the focal node could also represent a completely unseen strain, as long as the context leaf nodes were seen during training. Retained branches were represented by edges in both directions. Each directed edge carried three attributes: its branch length and the numbers of graph edges separating its source and destination nodes from the focal strain, with both hop distances divided by 10 for numerical stability. The focal strain was represented by 19 genome-level features describing genome composition, coding content, translation machinery and assembly quality (Supplementary Table 2). Selected features were log-transformed before standardisation using means and standard deviations calculated from genomes assigned to the training partition. These statistics were also applied to validation and test strains, while the binary selenocysteine indicator remained unscaled.

For held-out strains, prediction required only their placement in the reference phylogeny and the corresponding genomic features. Neighbouring training strains supplied learned phylogenetic context embeddings, while the focal representation was computed from the genomic features. In this way, strain-level context could be reused across genes using phylogenetic relationships and strain genomic features, without requiring a target-gene homologue alignment.

We visualised the three Phylo token types for 2,000 training strains selected by phylogenetic distance to an *Escherichia coli* reference (`RS_GCF_036503815.1`). For each token type, the 1,536-dimensional vectors were L2-normalised and separately reduced to 50 principal components, with centring and without whitening. Two-dimensional Barnes–Hut t-SNE projections [50, 51] were computed using scikit-learn v1.7.2 [52] with Euclidean distance, perplexity 30, learning rate 200, 1,000 iterations, and PCA initialisation. Points were coloured by the median patristic distance to the reference among strains of the same genus within the selected cohort. For each pair of strains, we calculated the cosine distance between their individual focal strain tokens and, separately, between their evolutionary context tokens in the original 1,536-dimensional spaces. We then calculated Spearman’s correlation between the two sets of distances.

### Model training

We trained PhyloCodon from scratch by teacher-forced next-nucleotide prediction, minimising cross-entropy averaged over non-padding target tokens. Label smoothing was 0.0 in stage 1 and 0.02 thereafter. For training stability, we stored model parameters and performed layer normalisation and loss computations in float32, with `torch.amp.autocast` disabled. TensorFloat-32 was enabled for CUDA matrix multiplications and cuDNN operations. Variable-length FlashAttention [53] used `bfloat16` query, key and value tensors, and its outputs were converted back to float32.

Optimisation used AdamW [54] (β_1_ = 0.9, β_2_ = 0.999, ϵ = 10^−8^) with PyTorch [55] DistributedDataParallel and the NCCL backend on NVIDIA A100-SXM4-80GB GPUs. Training proceeded across 19 checkpoint-linked stages using 16, 24 or 32 GPUs, with one process per GPU and no gradient accumulation. Per-process batch sizes ranged from 2 to 12 sequences, giving nominal global batch sizes of 48–384 sequences. For natural genes, the maximum protein length was 200 amino acids in stages 1 and 2 to enable efficient pretraining with larger batches, and 800 thereafter. Learning rates followed cosine-decay schedules with stage-specific warmup settings and component multipliers. Configured base learning rates were 10*^-^*^4^ in the initial two stages and 3 × 10*^-^*^7^ in the final two. Stage-specific batch sizes, weight decay, gradient clipping, spike-triggered learning-rate adjustments and optimiser and scheduler restoration settings are provided in Supplementary Tables 3 and 4.

Main-model analyses used the final stage-19 checkpoint saved at global step 4.6 x 10^6^, with an effective learning rate of 2.023 x 10*^-^*^7^ across optimiser groups. Adjustments between stages addressed observed training instabilities and changes in GPU availability. Infrastructure interruptions also required checkpoint restarts. The main-model training runs used approximately 74,100 A100 GPU-hours up to the final checkpoint.

### Synthetic sequence augmentation

With probability 0.01, we used a newly generated synthetic sequence instead of a natural one during the final two training stages. Each synthetic amino acid sequence began with methionine, followed by residues sampled independently and uniformly from the 20 canonical amino acids. For each residue, we sampled a synonymous codon uniformly. Protein lengths were sampled uniformly from 500–1,500 amino acids in stage 18 and 500–1,200 in stage 19, including both endpoints. Synthetic sequences used a two-node dummy graph with zero node features and edge attributes, together with a strain embedding initialised from the mean of the existing strain embeddings. Synthetic and natural sequences contributed to the same masked next-nucleotide loss.

### Ablation-model configurations and training

To compare phylogenetic and strain-identity conditioning, we trained two *Enterobacteriaceae*-specific models with matching encoder and decoder dimensions. Both used eight-layer amino acid encoders and eight-layer nucleotide decoders, with model dimension 512, four attention heads and feed-forward dimension 2,048. The phylogenetic model used eight graph-network blocks of width 64 to generate three phylogenetic tokens, with cross-attention to these tokens in the first encoder and decoder layers. The strain-token model prepended a learned 512-dimensional strain embedding to both sequence inputs, shared between encoder and decoder. The models had 62.24 M and 59.12 M parameters, respectively (Supplementary Table 5). Both models were trained from scratch by teacher-forced next-nucleotide prediction on 2,109,673 coding sequences from 536 training strains, using genes encoding proteins shorter than 800 amino acids. Each sampling cycle drew four genes per strain with replacement, giving 2,144 sequences across all GPUs. Training used AdamW on eight GPUs, with 16 sequences per GPU and no gradient accumulation. One-cycle learning-rate schedules [56] used a maximum rate of 3 x 10*^-^*^4^, a warmup of 500 sampling cycles and cosine annealing.

Every 500 sampling cycles, we evaluated cross-entropy on 1,024 sequences sampled uniformly with replacement from a fixed validation panel of 1,024 genes. The panel was selected using random seed 13 and contained genes encoding proteins of 800–820 amino acids from 516 training strains, with at most three genes per strain. We selected checkpoints with the lowest validation cross-entropy: 0.283088 after 6,001 sampling cycles for the phylogenetic model and 0.284260 after 35,001 cycles for the strain-token model. These corresponded to approximately 6.10 and 35.57 equivalent passes through the training dataset, calculated as cumulative sequence draws divided by the number of training sequences.

We additionally trained one independent single-strain transformer for each of the 40 evaluated strains, without phylogenetic or strain-token conditioning. Each had 1,044,680 parameters, four encoder and four decoder layers, model dimension 96, four attention heads, feed-forward dimension 384 and dropout 0.1. Training used teacher-forced next-nucleotide prediction on shuffled strain-specific datasets of genes encoding proteins shorter than 800 amino acids. Models were trained in parallel, each on one GPU. All models used batch sizes of two sequences for training and validation, with a maximum of 500,000 training steps (Supplementary Table 6). Every 1,000 steps, we evaluated all eligible validation genes encoding proteins of 800–820 amino acids. Checkpoints were selected by validation codon accuracy, with early stopping after ten consecutive checks without an improvement greater than 10^−5^ over the best recorded value.

### Autoregressive sequence generation

For autoregressive generalisation experiments, PhyloCodon received the amino acid sequence and phylogenetic context without native nucleotide inputs. Decoding began with a start token and proceeded greedily, selecting the most probable permitted nucleotide at each step. Synonymous constraints restricted nucleotide choices to prefixes compatible with a codon encoding the corresponding amino acid. For initial methionine, the permitted initiation codons were ATG, GTG, TTG, CTG, ATT, ATC and ATA. Generation used cached attention keys and values with dropout disabled.

For evaluations restricted to the first 800 codons, the encoder received the complete protein sequence, while nucleotide generation was capped at 2,400 bases. The end-of-sequence token was suppressed until all input amino acids had been encoded; generation terminated upon this token or the prescribed output-length limit. Terminal stop codons were not explicitly imposed. Special tokens were removed from decoded nucleotide sequences.

### Statistical codon baselines

Most-frequent-codon (MFC) baselines selected the most frequent synonymous codon for each amino acid using strain-specific codon counts. For intra-strain evaluation, counts were calculated from all available coding sequences of the evaluated strain, excluding the evaluated genes, which encoded proteins longer than 800 amino acids. For inter-strain evaluation, MFC used codon frequencies calculated from all available coding sequences of the nearest phylogenetic training strain.

First-order Markov models conditioned codon probabilities on the preceding codon and current amino acid. Second-order models additionally conditioned on the second preceding codon. For intra-strain evaluation, count tables were estimated separately for each strain from training genes encoding proteins of at most 800 amino acids. For inter-strain evaluation, tables were estimated from all available coding-sequence records of the nearest phylogenetic training strain, without an additional protein-length restriction. Counts were accumulated within genes up to the first stop codon. Invalid codons were skipped, and transitions were not counted across invalid codons or gene boundaries.

Conditional probabilities were estimated by normalising observed counts without pseudocounts. Unavailable or unobserved contexts triggered backoff from second-order to first-order and then to amino-acid-specific codon frequencies. Unobserved codons within an observed context retained zero probability.

For these generalisation experiments, Markov models received the native first codon as input and retained it in the output. Subsequent codons were predicted under synonymous constraints, starting from the second codon. First-order predictions used Viterbi decoding. Second-order predictions used greedy decoding for accuracy comparisons and Viterbi decoding for codon-usage recovery.

### Generalisation to unseen strains

We randomly selected 80 *Enterobacteriaceae*, 20 *Bacillaceae* and 80 *Streptomycetaceae* strains held out from PhyloCodon training and evaluated genes encoding proteins shorter than 800 amino acids (Fig. 3a–c). *Enterobacteriaceae* and *Streptomycetaceae* each comprised four groups of 20 strains ordered by phylogenetic distance to the nearest training strain; *Bacillaceae* formed one group. We calculated the fraction of native codons recovered per gene and averaged these accuracies within each strain, weighting genes equally. We expressed each method’s accuracy as a percentage-point difference from the target-strain most-frequent-codon (MFC) oracle.

For codon-usage recovery, we summed codon counts across the evaluated genes within each strain, separately for native and generated sequences. For each amino acid with synonymous alternatives, we normalised both native and generated codon counts by the corresponding amino-acid count in the native sequences. We then calculated Pearson’s correlation between the native and generated fractions across codons within each strain.

### Generalisation to unseen genes

Natural genes encoding proteins longer than 800 amino acids were excluded from PhyloCodon training. We evaluated 9,806 such genes from 50 training strains selected at random from those with CheckM [57] completeness ≥ 90%, contamination ≤ 5% and strain heterogeneity ≤ 20%. We scored only codons 1–800 to match the maximum protein length used for natural training sequences. For each strain, we calculated codon frequencies conditional on amino acid identity. We then compared native and generated frequencies using Pearson’s correlation across all 2,950 combinations of 50 strains and 59 codons (Fig. 3d).

To assess how prediction accuracy varied with similarity to training genes, we estimated each held-out gene’s maximum codon identity among detected training hits (Fig. 3e). Using MMseqs2 [58], we searched the first 800 amino acids of each query against proteins of at most 800 amino acids from the training index, restricting the search to the query strain and its phylogenetic neighbours. We used the protein alignments and reported query and target start positions to map up to 100 hits per query to their native codons. We defined maximum codon identity as the largest number of exact codon matches to a single hit divided by 800. Unaligned query positions counted as mismatches; queries without a hit received zero identity. We averaged gene-level accuracy gains over MFC within each strain in four bins of percentage codon identity: [0, 10), [10, 20), [20, 40) and [40, 60), requiring at least three genes per strain and bin.

For 9,806 genes from the same 50 strains, we compared PhyloCodon and MFC using corpus BLEU-2 and BLEU-4 (Fig. 3h,i). PhyloCodon sequences were generated by greedy autoregressive decoding with 64 phylogenetic neighbours. Treating each codon as one token, we calculated scores against the native 800-codon prefixes within each strain and identity bin, using the same three-gene minimum. We used SacreBLEU v2.6.0 [59] with no additional tokenisation, exponential smoothing and effective-order adjustment disabled.

### Model ablations and checkpoint evaluation

Across 40 randomly selected *Enterobacteriaceae* training strains, we compared full PhyloCodon, an *Enterobacteriaceae*-only phylogenetic model, an *Enterobacteriaceae*-only strain-token model and independent single-strain transformers. Architecture and training configurations are summarised in Supplementary Tables 5 and 6. We evaluated held-out genes in four protein-length bins: 821–899, 900–999, 1,000–1,199 and 1,200–2,000 amino acids, scoring the first 800 codons of each gene. We generated sequences autoregressively using greedy decoding, conditioning each prediction on previously generated nucleotides. A codon was counted as correct when the generated triplet matched the corresponding native codon. We calculated accuracy by pooling correct and scored codon counts across genes within each strain and length bin and reported the percentage-point difference from strain-specific MFC accuracy (Fig. 3f).

To assess performance during training, we evaluated PhyloCodon checkpoints at 0.95, 1.5, 2.5, 3.3, 4.1 and 4.6 million steps (Fig. 3g). For intra-strain evaluation, we scored the first 800 codons of genes encoding proteins of 801–820 amino acids from *Enterobacteriaceae* training strains. For inter-strain evaluation, we used proteins of 100–800 amino acids from validation strains and scored all corresponding codons. We calculated teacher-forced codon accuracy by pooling correct and scored codon counts across genes within each evaluation cohort. We reported percentage-point differences from the corresponding pooled MFC accuracy. The *Enterobacteriaceae*-only phylogenetic model was evaluated on the same cohorts.

### Comparison with CodonTransformer

Both models received the same full protein sequences, with no native DNA supplied during inference. PhyloCodon generated codons autoregressively using greedy decoding with codon constraints, allowing alternative start codons for initial methionine. CodonTransformer used deterministic prediction with full attention, with codon choices constrained to encode the input protein.

For the intra-strain comparison, we randomly selected five PhyloCodon training strains with an exact assembly match to a mapped CodonTransformer source and used the corresponding CodonTransformer organism label. For each strain, we evaluated 100 genes encoding proteins of 801–1,200 amino acids and scored codons 1–800 (Fig. 3j). All 500 genes were excluded from PhyloCodon training by length. To assess overlap with CodonTransformer’s released training data, we compared native coding sequences with those released under the corresponding organism label, after removing terminal stop codons where present. We found exact matches for 381 of 500 genes (76.2%). For the inter-strain comparison, we evaluated 88 strains held out from PhyloCodon training. For each strain, we scored the full coding sequence, excluding the terminal stop codon, for 100 genes encoding proteins of at most 800 amino acids (Fig. 3k). PhyloCodon used a graph centred on the target strain with 64 neighbours from its training set. CodonTransformer used the organism label of the nearest mapped source: *Bacillus subtilis* (32 target strains),

*Erwinia amylovora* CFBP1430 (26), *Pantoea dispersa* (21) or *Kosakonia radicincitans* (9). For each model, we averaged gene-level codon accuracies within each strain, using the same 100 genes for both models.

We defined *r* = *d*_PC_*/d*_CT_, where *d*_PC_ and *d*_CT_ are the phylogenetic distances from the target strain to the nearest PhyloCodon training strain and the nearest mapped CodonTransformer source, respectively. The combined cohort comprised 38 initially distance-matched strains and 50 additional strains, all with 0.8 *< r <*2. The analysis bins *r <* 1, 1 ≤ *r <* 1.5 and *r* ≥ 1.5 contained 33, 23 and 32 strains, respectively. We retained the 32 target strains assigned to the *Bacillus subtilis* CodonTransformer label.

### Statistical comparisons

For Fig. 3, we used two-sided paired Wilcoxon signed-rank tests, pairing strain-level values within each group unless otherwise specified. We compared PhyloCodon with the first-order Markov model for codon accuracy (panels b,e), the second-order Markov model for codon-usage recovery (panel c) and MFC for BLEU scores (panels h,i). The ablation comparisons (panel f) compared the *Enterobacteriaceae*-only phylogenetic model with the strain-token model and with full PhyloCodon. For CodonTransformer comparisons, we paired gene-level accuracies within each strain (panel j) or strain-level mean accuracies within each distance group (panel k). We applied Holm correction across the five within-strain tests in panel j; all other *P* values shown in this figure were unadjusted for multiple comparisons.

### Heterologous host conditioning

We analysed 500 randomly selected genes from the reference *Escherichia coli* genome `RS_GCF_036503815.1`, conditioning PhyloCodon separately on the reference strain and each of its 63 nearest neighbours in the GTDB r226 bacterial phylogeny. Each host served as the focal strain in its corresponding phylogenetic context graph. For each gene, we held the full amino acid input fixed and generated one sequence per host using greedy autoregressive decoding. Comparisons used the first *L* codons, where *L* is the input protein length.

We calculated the log probability of each generated codon by summing the natural-log probabilities of its three nucleotides, each conditioned on the preceding nucleotides generated for that host. We compared codon identities and log probabilities at corresponding positions with those from reference-conditioned generation. For each host, we calculated codon-change fractions and mean absolute log-probability changes by pooling valid codon positions across genes. Valid positions required complete A/C/G/T triplets and, for probability comparisons, finite scores. We calculated natural codon-usage distributions from each host’s training-set coding sequences. For sequences with lengths divisible by three, we removed any terminal stop codon and counted complete, unambiguous triplets in frame, retaining internal stops. We summed counts across genes, added a pseudocount of 1 per codon and normalised across all 64 codons. We measured codon-usage divergence using Hellinger distance from the reference distribution and phylogenetic distance using tree branch lengths. Using the 63 non-reference hosts, we fitted a separate ordinary least-squares model for each host-level response, with both distances as predictors, an intercept and no interaction term. Reported *R*^2^ values were calculated on the observations used to fit each model.

### Codon dependencies and RNA structure

We assessed codon dependencies by introducing synonymous substitutions, following nucleotide dependency analysis [12], while holding amino acid inputs and source-organism conditioning fixed. We defined the dependency from query codon *q* to target codon *t* as

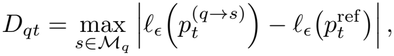

where *M_q_* contains all synonymous query substitutions and ℓ_ϵ_ denotes log_2_ odds after clipping probabilities to [ϵ, 1 − ϵ], with ϵ = 10*^-^*^6^. Here, 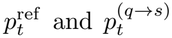 denote the probabilities of the native target codon before and after query substitution, respectively. We calculated each probability as the product of its three teacher-forced nucleotide probabilities, each normalised over A, C, G and T.

We predicted RNA structures and pairing probabilities using RNAfold v2.7.2 [30] with default parameters and partition-function calculation enabled. For the *Lysobacter* valyl-tRNA synthetase example (`NOT88513.1`), we folded the full 2,946-nucleotide coding sequence and manually selected a GGG/GCC codon pair for illustration. For directional perturbations, we examined base pairs in the minimum-free-energy (MFE) structure within nucleotides 2038–2097 (one-based, inclusive), using the upstream site as the query. We calculated synonymous target-codon probabilities autoregressively without renormalisation across synonymous codons and expressed changes as mutant-minus-reference differences in log_2_ odds using the same clipping threshold.

The stem analysis comprised 24 substitutions across eight paired positions. Substitutions changed the query nucleotide involved in base pairing and allowed both compatible and incompatible synonymous target codons. We refolded full-length mutant sequences and retained mutants when pairing within ± 3 nucleotides of the original endpoints was supported by the MFE structure or a pairing probability ≥ 0.3. Compatible pairing included A–U, G–C and G–U. For both reference and mutant predictions, we calculated the total probability of target codons compatible with the mutated query, then averaged these values across mutations at each position. We also counted mutations for which the highest-probability synonymous target codon was compatible with the mutated query. For terminal pair 1, we refolded full-length sequences after TCT→TCC, TCA, TCG or AGC substitution and assessed loss of the terminal pair and retention of the other 25 reference MFE pairs at their original coordinates.

For the broader benchmark, we randomly selected 500 held-out genes with indexed protein lengths of 801–1, 000 amino acids from training strains: 95 from the reference *Escherichia coli* strain and one from each of 405 other organisms. We replaced four initially selected genes whose nucleotide lengths were not divisible by three with the first eligible genes in training-index order, preserving cohort composition.

We labelled codon pairs as positive when the maximum RNAfold pairing probability across their constituent nucleotide pairs was ≥ 0.3. For each gene, we calculated the area under the receiver operating characteristic curve (AUROC) from finite off-diagonal dependency scores within separation bins of 3–12, 13–24, 25–48, 49–96 and ≥97 codons (500 genes per bin). For each gene and bin, we generated 50 null replicates by permuting dependency scores among pairs with identical codon separation while keeping structural labels fixed. We expressed AUROC above chance as 100(AUROC *-* 0.5). One-sided empirical *P* values were calculated as

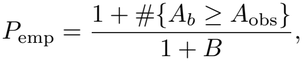

where *A*_obs_ is the observed AUROC and *A_b_* denotes one of *B* finite shuffled AUROCs. Significance required an observed AUROC above the mean shuffled AUROC and *P*_emp_ *<* 0.05, without adjustment for multiple comparisons.

### Codon-ramp selection and evaluation

We randomly selected 1,000 training organisms with at least five proteins of 801–1, 200 amino acids and reservoir-sampled 50,000 candidate sequences with min(*L*_AA_, ⌊*L*_NT_/3⌋) between 801 and 1, 200, where *L*_AA_ and *L*_NT_ denote amino-acid and nucleotide sequence lengths, respectively. Requiring at least 20 valid codon weights in codons 2–30 and 35 in codons 31–80 retained 49,997 candidates.

Organism-specific codon counts were calculated from all available training coding sequences, counting sense codons that matched the annotated amino acid. Codon weights were defined as counts divided by the maximum within each synonymous family, retaining families with at least 25 observations. Selection statistics excluded single-codon families and unavailable weights. Low-usage codons had weights ≤ 0.30.

Let *A* and *B* denote mean weights in codons 2–30 and 31–80, respectively, and *f*_low*,A*_ the low-usage fraction in A. Ramp candidates satisfied *f*_low*,A*_ *≥* 0.30 and *B − A ≥* 0.20 and were ranked by *f*_low*,A*_ + (*B − A*). Among remaining candidates, no-ramp controls satisfied *f*_low*,A*_ *≤* 0.10 and │*B − A│ ≤* 0.03 and were ranked by increasing *│B − A│*. After excluding missing or ambiguous nucleotide sequences, the top 500 eligible genes were retained in each group. Random controls comprised 500 genes sampled without replacement from the remaining background pool. Groups were not organism-matched, and selection preceded dependency scoring.

Dependencies were calculated as described above over codons 2–80. Within each gene, finite dependencies with query preceding target were averaged over codons 2–*x*, for *x* = 11, 21, 31, 41, 51, 61, 71, 80. Group means weighted genes equally.

The first 81 codons were generated autoregressively with synonymous-codon constraints, full amino-acid inputs and no native nucleotide prefix. Each gene was sampled 16 times (temperature 1.0; top-*p* 0.95). Excluding four genes containing nonstandard amino-acid residues (U) left 499 ramp, 498 random-background and 499 no-ramp genes.

Regional codon adaptiveness was calculated as the geometric mean of positive, finite codon weights using the CAI formulation [60], with methionine and tryptophan assigned weight 1. Ramp strength was defined as ΔCAI = CAI(32–81) − CAI(2–31). These evaluation windows differed from the selection windows of 2–30 and 31–80. Generated-sequence metrics were averaged across the 16 runs for each gene.

### Conservation cohorts and homologue alignment

We sampled 60 training strains with CheckM [57] completeness ≥ 90%, contamination ≤ 5% and strain heterogeneity ≤ 20%. From each strain, we randomly selected two eligible genes encoding proteins of 800–1,100 amino acids, yielding an initial cohort of 120 genes.

For each strain, we screened 200–500 records encountered in this protein-length range. Sequence-quality checks required canonical amino acids, consistent protein and coding-sequence lengths, coding-sequence lengths divisible by three, no internal stop codons and at most 1% ambiguous nucleotides. An additional terminal stop codon was permitted. We retained strains if at most 1% of screened records failed these checks and at least 95% of passing records began with an allowed start codon (ATG, GTG, TTG, CTG, ATT, ATC or ATA). The two genes selected from each strain also had to satisfy the start-codon requirement.

For each query, we searched its first 800 amino acids against protein records of at most 2,000 amino acids from the training-strain corpus, restricting the search to the focal strain and its 500 phylogenetic context strains. All 120 query records were excluded from the search database. MMseqs2 searches used sensitivity 7.5, an E-value threshold of 10*^-^*^3^, a maximum of 512 search hits and no minimum sequence-identity threshold. We required at least 80% query coverage and retained panels of 32–128 homologue hits. Panel construction retained 95 genes from 54 strains. All retained genes encoded proteins of 801–1,100 amino acids, exceeding the maximum protein length used for natural training sequences.

Before alignment, we excluded homologues from the focal strain and coding sequences identical to the focal sequence. We required coding sequences to be unambiguous, satisfy the frame and protein-length checks, and contain no internal stop codons. We removed duplicate organism–coding-sequence pairs and required at least 32 homologues after filtering. We translated the full coding sequences using the standard genetic code and removed terminal stops. We aligned the translated sequences with MAFFT [61] using `--auto` and mapped the alignments back to codons. The focal sequence defined alignment coordinates but was excluded from conservation counts and gap fractions.

For the expanded accuracy analysis, we screened additional genes encoding proteins of 801–1,100 amino acids from the same 54 strains, excluding the original candidate genes. We excluded original query records and potential expansion-query records from the expansion search databases. Hits meeting the query-coverage threshold were ranked by decreasing bit score, query coverage and amino acid identity, retaining up to 128 hits per query before applying the alignment filters. We used five equal-width conservation bins spanning [0, 1] and continued screening until each bin contained eligible positions from at least 20 distinct genes per strain. The resulting cohort contained 999,047 positions from 1,419 genes.

### Synonymous conservation and model confidence

We analysed the first 800 codons of each focal gene. Positions were eligible if the focal amino acid had more than one synonymous codon, at least five homologues encoded that amino acid, at most 50% of homologues had alignment gaps at that position, and the translated focal codon agreed with the annotated amino acid.

We defined synonymous conservation as 1 – *H*(*p*)*/* ln *K*, where *H*(*p*) is Shannon entropy calculated using natural logarithms, *K* is the number of synonymous codons and *p* is their empirical frequency distribution among homologues encoding the focal amino acid. We calculated model confidence using the same expression, with predicted probabilities normalised over the synonymous codon set. Codon probabilities were calculated by branching over nucleotides within each codon while keeping preceding codons fixed to the native sequence.

The confidence analysis included 68,077 positions across the 95 genes. All correlation models used the same eligible positions, requiring finite values for every conservation and confidence definition evaluated. We calculated unadjusted Pearson correlations and correlations between residuals obtained by regressing confidence and conservation separately on additive gene effects.

The fully adjusted model additionally included a binary indicator for G or C at the third position of the focal codon, relative codon position *i/L*, log-transformed gene length log(1 + *L*), the native codon’s organism-specific adaptiveness weight, synonymous-codon weight dispersion, and categorical amino acid and codon identities. Here, *i* is the one-based codon position and *L* is the number of triplets in the stored full coding sequence, including a terminal stop when present. We defined synonymous-codon weight dispersion as

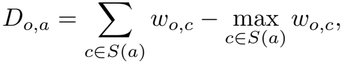

where *w_o,c_* is the adaptiveness weight of codon *c* in organism *o* and *S*(*a*) is the synonymous codon set for amino acid *a*. We included categorical effects additively and handled redundant columns in the design matrix using rank-aware least-squares projection.

We calculated partial *R*^2^ for confidence as 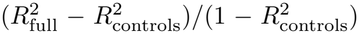. Within-gene correlations used unsmoothed values. For illustration, we selected the gene with the highest correlation among 20 candidate genes. Only its displayed trajectory was averaged over five successive retained positions.

### Codon accuracy and motif transfer

In the expanded conservation cohort, we compared the highest-probability synonymous codon under teacher forcing with the observed codon. The organism-specific most-frequent-codon (MFC) baseline used counts from 304,355 training-background genes encoding at most 800 amino acids. Both methods were evaluated at the same positions. We calculated accuracy within each organism and bin, then averaged equally across organisms. Relative error reduction was calculated as 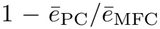 and reported as a percentage, where 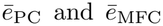 are the mean organism error rates within each bin for PhyloCodon and MFC, respectively.

We selected amino-acid motifs separately for each organism using five-fold cross-validation on training genes. Identical protein sequences were assigned to the same fold. Motifs required at least 20 occurrences across at least 10 genes and 10 distinct protein sequences. The target was the central codon for three- and five-residue motifs; the two central codons were assessed separately for four-residue motifs. For each held-out occurrence, we compared the log probability of the observed target codon under motif lookup with that under the organism-specific codon distribution for the same amino acid. Both distributions were estimated from the other folds. A motif qualified if it occurred in at least two folds and the log-probability gain, averaged first within genes and then across genes, was greater than zero.

On held-out long genes, we compared PhyloCodon, first- and second-order Markov models and motif lookup against MFC. Teacher forcing used native preceding codons; local autoregressive generation started from the native sequence preceding each motif and used generated codons within it. Accuracy was averaged over positions with synonymous alternatives across the whole motif, counting each occurrence once even if both central codons qualified. Results were averaged successively by gene, motif and organism.

### Agreement with homologue consensus

For each of 40 randomly selected *Enterobacteriaceae* strains, we sampled one gene from each of four protein-length intervals: 821–899, 900–999, 1,000–1,199 and 1,200–2,000 amino acids, yielding 160 genes. Thirteen genes did not yield eligible homologue panels, which required at least 32 homologues, leaving 147 genes from all 40 strains.

We evaluated the *Enterobacteriaceae*-only phylogenetic and strain-token models under teacher forcing at codons 1–800, using full-length inputs. At each position, we defined the homologue consensus as the most frequent synonymous codon among homologues encoding the focal amino acid. Of 107,918 eligible positions, we excluded 2,396 with ties for the most frequent synonymous codon, leaving 105,522 paired sites. We pooled sites within each strain before calculating the difference in consensus agreement between the two models.

### Statistical analysis

Mean dependency curves are shown with the standard error of the mean across genes. For the RNAfold benchmark, 95% percentile confidence intervals for mean AUROC above chance and the percentage of genes meeting the significance criterion were obtained from 5,000 gene-level bootstrap resamples within each separation bin. Ramp-minus-control mean differences were accompanied by 95% percentile intervals from 5,000 independent within-group gene resamples. Dependency distributions were compared using two-sided Mann–Whitney *U* tests, with Benjamini–Hochberg correction across 16 comparisons: two controls at each of eight window endpoints. For ramp strength, correction was applied jointly to 12 tests: six two-sided Mann–Whitney *U* comparisons among the three groups for natural and generated sequences, and six one-sided Wilcoxon signed-rank tests for ramp strength greater than zero across the three groups and two sequence types.

Natural and mean generated ramp strengths were compared using Pearson correlation across the combined 1,496 genes. A least-squares line was fitted, with a pointwise 95% confidence band obtained from 2,000 bootstrap resamples of gene-level natural–generated pairs. Sampling runs were averaged within genes before gene-level comparisons.

For Fig. 5a–c, confidence intervals were obtained from 1,000 whole-gene bootstrap resamples, refitting controls in each draw. For Fig. 5g,h, pointwise 95% percentile intervals used 20,000 organism resamples shared across methods and bins. PhyloCodon and motif lookup were compared by two-sided paired Wilcoxon signed-rank tests across organisms, with Benjamini–Hochberg correction across six motif-length and prediction-mode combinations. For Fig. 5k, the mean paired difference in consensus agreement was assigned a 95% percentile interval from 10,000 organism resamples. A one-sided exact binomial test compared the proportion of nonnegative organism differences with 0.5; no differences were zero.

## Data availability

The bacterial reference phylogeny and genome metadata are available from the Genome Taxonomy Database (GTDB), release 226. Annotated protein and coding sequences are available through NCBI Datasets. Processed datasets, phylogenetic graphs and source data underlying the figures will be publicly available upon publication through Zenodo (https://doi.org/10.5281/zenodo.25215767).

## Code availability

The PhyloCodon source code, trained model checkpoint and analysis scripts will be publicly available upon publication through Zenodo (https://doi.org/10.5281/zenodo.25215767). Software dependencies and their versions are documented in the accompanying reproducibility archive.

## Funding

This work was supported by the Hessian Ministry of Science and Research, Arts and Culture (HMWK) through the LOEWE Chair of Excellence Professorship awarded to H.K. (grant no. LOEWE/4a/519/05/00.003(0007)/121).

## Acknowledgements

We gratefully acknowledge support from the hessian.AI Service Center (funded by the Federal Ministry of Research, Technology and Space, BMFTR, grant no. 16IS22091) and the hessian.AI Innovation Lab (funded by the Hessian Ministry for Digital Strategy and Innovation, grant no. S-DIW04/0013/003).

## Author contributions

P.F. and H.K. formulated the hypothesis that combining a neural sequence model with a graph neural network operating on phylogenetic trees would yield codon predictions reflecting site-specific conservation of synonymous codon choice. P.F. designed the model architecture, developed the software, trained the models, performed all computational experiments and analyses, and prepared all figures. H.K. supervised the research, contributed to the evaluation strategy and scientific interpretation, and acquired funding. A.J.E. and D.K. advised on strain selection and biological aspects of the study. P.F. wrote the manuscript with scientific and editorial input from H.K. and manuscript feedback from A.J.E. and D.K.

## Competing interests

H.K. is Chief Technology Officer of SRTD Biotech GmbH, a company working on AI-driven RNA design. The remaining authors declare no competing interests.

## AI use declaration

The authors used ChatGPT (OpenAI) as a tool to assist with code development, manuscript preparation and language editing. The authors reviewed all content and take full responsibility for the manuscript.

## Notes

### Summary of Updates

Revised the title, added an author's middle initial, and included funding, data availability and code availability statements.

