## Supplementary material for "A phylogeny-aware sequence model captures site-specific conservation and dependencies in bacterial codon choice"

### Supplementary Information

#### Model architecture and training configuration

**Supplementary Table 1**: Architecture, tokenisation and dropout settings of the full PhyloCodon model. Dropout probabilities refer to training; dropout was disabled during evaluation.

| Setting | Value or implementation |
| --- | --- |
| Encoder / decoder depth | 32 / 32 transformer layers |
| Model / feed-forward dimensions | 1,536 / 6,144 |
| Attention heads / head dimension | 24 / 64 |
| Feed-forward network | Two linear maps with GELU between them; dropout after the second map |
| Transformer normalisation | Pre-layer normalisation, computed in float32 |
| Sequence attention | Noncausal encoder self-attention; causal decoder self-attention; decoder-to-encoder cross-attention |
| Position encoding | Rotary embeddings with base 10,000, applied to self-attention queries and keys; query-only rotation for phylogenetic attention; no rotary encoding in ordinary encoder–decoder cross-attention |
| Amino-acid vocabulary | 26 tokens: 20 canonical residues, U, *, and padding/start/end/unknown tokens. X maps to the unknown token |
| Nucleotide vocabulary | 8 tokens: A, C, G, T, and padding/start/end/unknown tokens. U maps to T and N maps to the unknown token |
| Padding and shifting | Batchwise right-padding; decoder input excludes the final token and targets exclude the start token |
| Graph hidden width | 64 |
| Graph propagation | Eight residual GCN–GATv2 blocks, comprising eight graph convolutions without degree normalisation and eight single-head GATv2 operations |
| Graph activations / normalisation | ReLU with pre-normalisation and residual addition for each graph convolution and graph-attention operation |
| Edge encoders | Separate multilayer perceptrons for graph-convolution weights and graph-attention attributes; three input attributes and hidden width 16 |
| Initial node representations | Genomic-feature projection at the focal node; organism lookup embeddings at context leaves; zero initialisation at remaining internal nodes |
| Conditioning tokens | One raw focal token, one post-propagation focal token, and one learned-query attention-pooled token over all graph nodes |
| Token dimension | 1,536 per token |
| Phylogenetic conditioning layers | First three encoder and first three decoder layers |
| Embedding and feed-forward dropout | 0.01 after sequence embeddings and the second feed-forward linear map |
| Sequence-attention dropout | 0.01 within variable-length self-attention and encoder–decoder cross-attention |
| Sequence-attention residual dropout | No additional dropout on the residual outputs of self-attention or encoder–decoder cross-attention |
| Phylogenetic-attention dropout | 0.01 on sigmoid attention weights and phylogenetic-attention residual outputs |
| Graph activation dropout | 0 |
| Pooling dropout | 0 |

**Supplementary Table 2**: Genomic features used to represent the focal strain. Features were derived from GTDB r226 genome metadata. Transformations precede standardisation; the binary selenocysteine indicator was not standardised.

| Feature | Definition | Transformation |
| --- | --- | --- |
| `genome_size` | Genome length in nucleotides | None |
| `gc_percentage` | Genomic GC percentage | None |
| `protein_count` | Annotated protein count | None |
| `coding_density` | Genomic coding density | None |
| `trna_count` | Transfer-RNA count | None |

| Feature | Definition | Transformation |
| --- | --- | --- |
| `trna_aa_count` | Number of amino acid types represented by annotated transfer RNAs | None |
| `lsu_23s_count` | 23S ribosomal-RNA count | None |
| `lsu_5s_count` | 5S ribosomal-RNA count | None |
| `ssu_count` | Small-subunit ribosomal-RNA count | $\ln(1+x)$ |
| `ncbi_rrna_count` | NCBI-reported ribosomal-RNA count | None |
| `contig_count` | Number of assembly contigs | $\ln(1+x)$ |
| `n50_contigs` | Contig N50 | $\ln(1+x)$ |
| `checkm_completeness` | CheckM genome-completeness estimate | None |
| `checkm_contamination` | CheckM contamination estimate | None |
| `checkm_strain_heterogeneity` | CheckM strain-heterogeneity estimate | None |
| `coding_bases` | Number of coding nucleotides | None |
| `ambiguous_bases` | Number of ambiguous nucleotides | None |
| `has_selenocysteine` | Indicator that the annotated selenocysteine transfer-RNA count exceeds zero | Binary |
| `growth_proxy` | Product of the 23S ribosomal-RNA and transfer-RNA counts divided by genome size in megabases | $\ln(1+x)$ |

**Preprocessing.** Missing `ncbi_rrna_count` values were replaced with zero. For each nonbinary feature, the transformed value was centred by its training-partition mean and divided by its training-partition sample standard deviation. Zero standard deviations were replaced with one. The resulting statistics were reused without refitting for validation and test strains.

#### Sequence length

Natural training genes were limited to 800 amino acids. Longer synthetic examples were introduced only in the final two training stages, as specified below.

**Supplementary Table 3**: Training stages contributing to the selected checkpoint. Natural-gene length limits and synthetic sequence length ranges are expressed in amino acids. A dash indicates that synthetic augmentation was not used.

| Stage | Step interval (millions) | Natural limit | Synthetic range | Base rate | Batch $b \times G = B$ | Warmup | Weight decay C/G/P | Resume |
| --- | --- | --- | --- | --- | --- | --- | --- | --- |
| 1 | 0.000–0.450 | 200 | — | $10^{-4}$ | $12 \times 32 = 384$ | 100,000 | 0.01/0.01/0.01 | Initial |
| 2 | 0.450–0.650 | 200 | — | $10^{-4}$ | $12 \times 32 = 384$ | 100,000 | 0.01/0.01/0.01 | W |
| 3 | 0.650–0.690 | 800 | — | $3 \times 10^{-5}$ | $3 \times 16 = 48$ | 100,000 | 0.01/0.01/0.01 | W |
| 4 | 0.690–0.900 | 800 | — | $3 \times 10^{-5}$ | $3 \times 24 = 72$ | 100,000 | 0.01/0.01/0.01 | W |
| 5 | 0.900–1.100 | 800 | — | $3 \times 10^{-5}$ | $3 \times 24 = 72$ | 100,000 | 0.01/0.01/0.01 | W |
| 6 | 1.100–1.200 | 800 | — | $8 \times 10^{-6}$ | $3 \times 24 = 72$ | 8,000 | 0.01/0.01/0.01 | W |
| 7 | 1.200–2.650 | 800 | — | $8 \times 10^{-6}$ | $3 \times 24 = 72$ | 8,000 | 0.01/0.01/0.01 | $S$ |
| 8 | 2.650–2.850 | 800 | — | $6 \times 10^{-6}$ | $3 \times 32 = 96$ | 8,000 | 0.01/0.01/0.01 | $S$ |
| 9 | 2.850–2.900 | 800 | — | $8 \times 10^{-6}$ | $3 \times 32 = 96$ | 20,000 | 0.01/0.01/0.01 | W |
| 10 | 2.900–3.000 | 800 | — | $6 \times 10^{-6}$ | $3 \times 32 = 96$ | 100,000 | 0.01/0.01/0.01 | W |
| 11 | 3.000–3.350 | 800 | — | $4 \times 10^{-6}$ | $3 \times 32 = 96$ | 100,000 | 0.01/0.01/0.01 | W |
| 12 | 3.350–3.400 | 800 | — | $4 \times 10^{-6}$ | $3 \times 24 = 72$ | 100,000 | 0.01/0.01/0.01 | W |
| 13 | 3.400–3.450 | 800 | — | $4 \times 10^{-6}$ | $3 \times 32 = 96$ | 100,000 | 0.01/0.01/0.01 | W |
| 14 | 3.450–3.600 | 800 | — | $10^{-5}$ | $3 \times 32 = 96$ | 10,000 | 0.02/0.02/0.02 | W |
| 15 | 3.600–3.650 | 800 | — | $10^{-5}$ | $3 \times 32 = 96$ | 100,000 | 0.001/0.1/0.1 | W |
| 16 | 3.650–3.670 | 800 | — | $2 \times 10^{-6}$ | $3 \times 32 = 96$ | 10,000 | 0.001/0.005/0.005 | W |
| 17 | 3.670–4.100 | 800 | — | $10^{-6}$ | $3 \times 24 = 72$ | 10,000 | 0.001/0.005/0.005 | W |
| 18 | 4.100–4.150 | 800 | 500–1,500 | $3 \times 10^{-7}$ | $2 \times 32 = 64$ | 0 | 0.001/0.005/0.005 | $OS$ |
| 19 | 4.150–4.600 | 800 | 500–1,200 | $3 \times 10^{-7}$ | $2 \times 32 = 64$ | 0 | 0.001/0.005/0.005 | $OS$ |

**Table notes.** C/G/P denotes the sequence-transformer/core, graph-network and phylogenetic-token parameter groups, respectively. Weight-decay values apply to parameters assigned to decay groups; parameters assigned to no-decay groups receive zero weight decay. In the batch column, $b$ is the number of sequences per process, $G$ is the number of GPUs and $B = bG$ is the nominal global batch size, with one process per GPU and no gradient accumulation.

**Checkpoint continuation.** Initial denotes training from scratch. W denotes loading model weights with newly initialised optimiser and scheduler states. $S$ denotes restoring the model weights and scheduler state with a newly initialised optimiser. $OS$ denotes restoring the model weights, optimiser state and scheduler state. For stages 18–19, optimiser-group learning rates were explicitly set to $3 \times 10^{-7}$ after checkpoint loading.

**Supplementary Table 4**: Component learning rates, gradient clipping and recovery settings. C/G/P has the same meaning as in Supplementary Table 3.

| Stage | Rate multipliers C/G/P | Clip scope | Clip norm | Hard threshold | Recovery steps | Recovery start factor | Guard rate gate | Cosine minimum factor |
|---|---|---|---|---|---|---|---|---|
| 1 | 1/1/1 | Global | 5 | — | — | — | — | 0.01 |
| 2 | 1/1/1 | Global | 5 | 80 | 50,000 | 0.01 | None | 0.01 |
| 3–4 | 1/1/1 | Global | 5 | 80 | 50,000 | 0.01 | 0.1 | 0.01 |
| 5 | 1/1/1 | Global | 20 | 300 | 50,000 | 0.01 | 0.3 | 0.01 |
| 6–8 | 1/0.2/1 | Global | 20 | 200 | 4,000 | 0.01 | 0.3 | 0.2 |
| 9 | 1/0.1/1 | Global | 20 | 200 | 4,000 | 0.01 | 0.3 | 0.2 |
| 10–11 | 1/0.1/1 | Global | 20 | 200 | 100,000 | 0.01 | 0.3 | 0.2 |
| 12 | 1/0.001/1 | Component | 200/200/100 | 5,000 each | 10,000 | 0.001 | 0 | 0.2 |
| 13 | 1/0.001/1 | Component | 10,000 each | $10^6$ each | 10,000 | 0.001 | 0 | 0.2 |
| 14 | 1/0.01/0.01 | Component | 10,000 each | $10^7$ each | 10,000 | 0.001 | 0 | 0.2 |
| 15–19 | 1/1/1 | Component | 10,000 each | $10^7$ each | 100,000 | 0.001 | 0 | 0.2 |

**Table notes.** Component thresholds apply separately to C/G/P. The guard rate gate is a minimum learning-rate/base-rate ratio for the finite-gradient hard-threshold guard in the historical implementation; nonfinite-gradient checks are separate.

### Ablation-model configurations

**Supplementary Table 5**: Architecture and training configurations of the *Enterobacteriaceae*-specific models. The sequence backbones had matched dimensions; the conditioning components differed. Each sampling cycle comprised 2,144 training examples, drawn with replacement as four genes per strain.

| Setting | Phylogenetic model | Strain-token model |
| --- | --- | --- |
| Total parameters | 62,240,976 | 59,123,208 |
| Encoder / decoder layers | 8 / 8 | 8 / 8 |
| Model dimension | 512 | 512 |
| Attention heads | 4 | 4 |
| Feed-forward dimension | 2,048 | 2,048 |
| Sequence-model dropout | 0.1 | 0.1 |
| Positional encoding | Rotary | Rotary |
| Graph-network hidden dimension | 64 | — |
| Graph-network residual blocks | 8 | — |
| Phylogenetic tokens | 3 | — |
| Phylogenetic cross-attention | First encoder and decoder layers | — |
| Prepended strain embedding | — | Shared between encoder and decoder |
| Optimiser | AdamW | AdamW |
| Maximum learning rate | $3 \times 10^{-4}$ | $3 \times 10^{-4}$ |
| Schedule | One-cycle, cosine | One-cycle, cosine |
| Warmup | 500 cycles | 500 cycles |
| Configured schedule length | 10,000 cycles | 50,000 cycles |
| Weight decay for decay groups | 0.05 | 0.05 |
| Global gradient-norm clipping | 0.5 | 0.5 |
| Label smoothing | 0 | 0 |
| GPUs | 8 | 8 |
| Batch size per GPU | 16 | 16 |
| Nominal global batch size | 128 | 128 |
| Gradient accumulation | None | None |
| Training seed | 42 | 42 |
| Validation interval | 500 cycles | 500 cycles |
| Validation draws per evaluation | 1,024 | 1,024 |
| Checkpoint-selection metric | Cross-entropy | Cross-entropy |
| Minimum validation cross-entropy | 0.283088 | 0.284260 |
| Completed cycles at selected checkpoint | 6,001 | 35,001 |
| Passed epochs | 6.10 | 35.57 |

AdamW used $\beta_1 = 0.9$, $\beta_2 = 0.999$ and $\epsilon = 10^{-8}$. Biases, one-dimensional parameters, normalisation parameters and embeddings were excluded from weight decay. One-cycle schedules used division factors of 25 and 10,000 for the initial and final learning rates, respectively, with fixed AdamW momentum parameters. The final batch of each sampling cycle contained 96 examples globally.

**Supplementary Table 6**: Architecture and training settings shared by all 40 single-strain transformers. Each model was trained independently on one GPU, with different models trained in parallel.

| Setting | Value |
| --- | --- |
| Parameters per model | 1,044,680 |
| Encoder and decoder depth | 4 layers each |
| Model dimension | 96 |
| Attention heads | 4 |
| Feed-forward dimension | 384 |
| Dropout | 0.1 |
| Positional encoding | Rotary |
| Training protein length | $< 800$ amino acids |
| Validation protein length | 800–820 amino acids (inclusive) |
| Optimiser | AdamW |
| AdamW $(\beta_1, \beta_2)$ | $(0.9, 0.999)$ |
| AdamW $\epsilon$ | $10^{-8}$ |
| Maximum learning rate | $3 \times 10^{-4}$ |
| Schedule | One-cycle with cosine annealing |
| One-cycle division factor | 25 |
| One-cycle final division factor | 10,000 |
| Weight decay for decay groups | 0.05 |
| Global gradient-norm clipping | 0.5 |
| Label smoothing | 0 |
| Training batch size | 2 |
| Warmup steps | 5,000 |
| Maximum training steps | 500,000 |
| Validation batch size | 2 |
| Validation interval | 1,000 steps |
| Checkpoint-selection metric | Codon accuracy |
| Early-stopping patience | 10 validation checks |
| Minimum improvement | $10^{-5}$ |

Biases, one-dimensional parameters, normalisation parameters and embeddings were excluded from weight decay. AdamW momentum parameters remained fixed during the one-cycle schedule. Validation codon accuracy pooled correct and total codons across all eligible validation genes within each strain. Training terminated upon reaching the early-stopping criterion or the maximum step budget.

### Supplementary figures

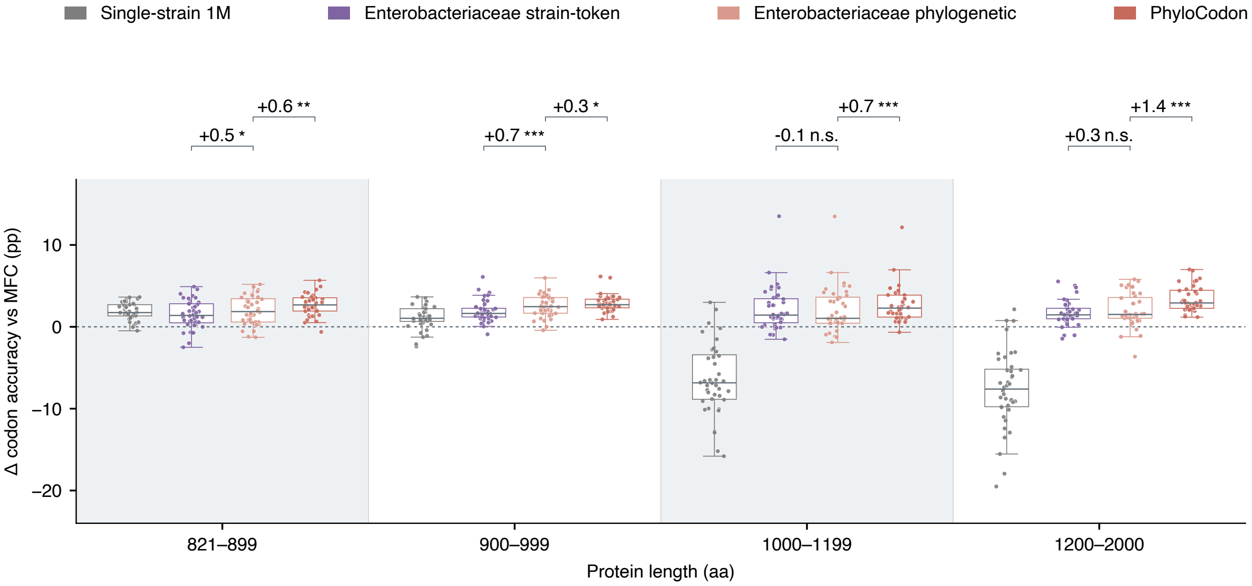



**Supplementary Figure 1**: **Full-range model-ablation comparison.** Full-range version of Fig. 3**f**. Codon accuracy from greedy autoregressive generation was evaluated over the first 800 codons of held-out genes from 40 *Enterobacteriaceae* training strains and expressed as the percentage-point gain over strain-specific most-frequent-codon predictions. Within each length bin, models are shown from left to right: single-strain Transformer, *Enterobacteriaceae*-only strain-token model, *Enterobacteriaceae*-only phylogenetic model and full PhyloCodon. Dots represent strain-level values; boxes show interquartile ranges, lines denote medians and whiskers extend to the most extreme observations within 1.5 interquartile ranges. Brackets compare the phylogenetic model with the strain-token model and full PhyloCodon with the *Enterobacteriaceae*-only phylogenetic model. Labels report mean paired differences in percentage points and nominal two-sided paired Wilcoxon signed-rank significance: $^{*}P < 0.05$, $^{**}P < 0.01$, $^{***}P < 0.001$; n.s., $P \geq 0.05$. The expanded vertical axis displays all observations.

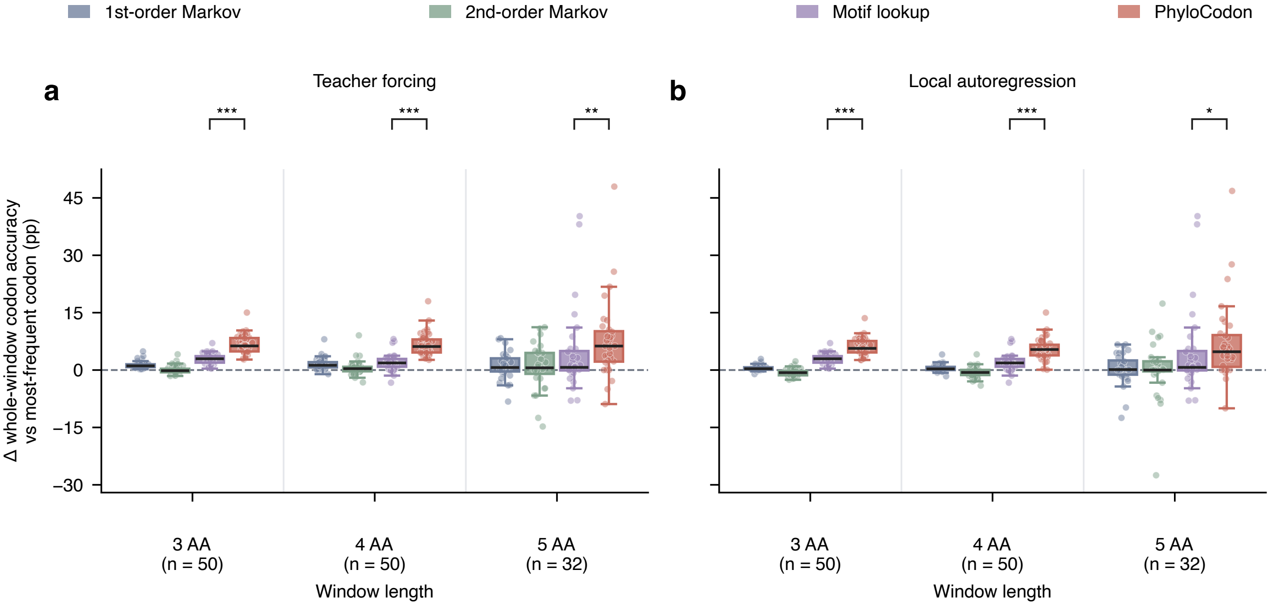


**Supplementary Figure 2**: **Full-range motif-transfer comparisons.** Full-range versions of Fig. 5**i,j**. Whole-window synonymous-codon accuracy gains (percentage points) over organism-specific most-frequent-codon predictions are shown for **(a)** teacher forcing and **(b)** local autoregressive generation. Dots represent organism-level values for three-, four- and five-amino-acid motifs ($n = 50$, 50 and 32, respectively). Boxes show interquartile ranges, lines denote medians and whiskers extend to the most extreme observations within 1.5 interquartile ranges. Brackets compare PhyloCodon with motif lookup using two-sided paired Wilcoxon signed-rank tests, with Benjamini–Hochberg correction across the six comparisons: $^{*}q < 0.05$, $^{**}q < 0.01$, $^{***}q < 0.001$. The expanded vertical axes display all observations.
